# Tuning Lateral Flow Immunoassay Sensitivity through Post-Synthesis Processing of Persistent Luminescent Nanoprobes

**DOI:** 10.64898/2026.12.17.774770

**Authors:** Zied Ferjaoui, Halima Es-Sahib, Clara Richard, Séphora Riahi, Robin Kuhner, Bruno Viana, Daniel Scherman, Nathalie Mignet, Antoine Maruani, Cédric Bouzigues, Cyrille Richard

## Abstract

Membrane-based lateral flow immunoassays (LFIAs) are attractive platforms for rapid and decentralized biomarker detection, yet their analytical sensitivity depends strongly on both the optical properties of the detection label and its behavior within the membrane. Here, we demonstrate that post-synthesis processing of persistent luminescent ZnGa_2_O_4_:Cr^3+^ (ZGO) nanoparticles provides an effective strategy for improving LFIA performance. ZGO nanoparticles were prepared by hydrothermal synthesis followed by thermal treatment (ZGO Cal) and subsequently subjected to mechanical grinding (ZGO Grd) and subsequent selective centrifugation (ZGO MD) to modulate their aggregation state and hydrodynamic size. The resulting ZGO Cal, ZGO Grd, and ZGO MD populations were functionalized with detection antibodies and evaluated in a sandwich LFIA for rabbit IgG detection. Although ZGO Cal exhibited the highest persistent luminescence intensity in suspension, its higher aggregation state resulted in lower analytical sensitivity. In contrast, the ZGO MD fraction, characterized by a smaller size and higher colloidal stability, exhibited lower overall luminescence but provided the best LFIA performance. Following optimization of the migration buffer, nanoparticle concentration, and migration time, a limit of detection of 0.2 ng mL^-1^ was achieved for a rabbit IgG after 30 min of migration. The assay further enabled rabbit IgG detection in human serum with a limit of detection of 0.1 ng mL^-1^. These results demonstrate that LFIA sensitivity is not governed solely by the brightness of the luminescent label but rather by the combined effects of persistent luminescence, colloidal state, and membrane migration. More generally, this study highlights nanoparticle post-synthesis processing as a simple and effective approach for tuning the analytical performance of persistent luminescent nanolabels in membrane-based immunoassays.

**Graphical Abstract:** In this study, the sensitivity of a persistent-luminescence lateral flow immunoassay (LFIA) was tuned by controlling the post-synthesis processing of ZnGa_2_O_4_ nanoparticles. Sequential grinding and centrifugal size selection reduced nanoparticle aggregation and improved their membrane transport, leading to a progressive improvement of the rabbit IgG LOD from 1 to 0.2 ng mL^-1^. Optimization of the migration time further demonstrated the importance of assay kinetics, while the optimized antibody-functionalized ZGO-AbD MD system enabled rabbit IgG detection in human serum.

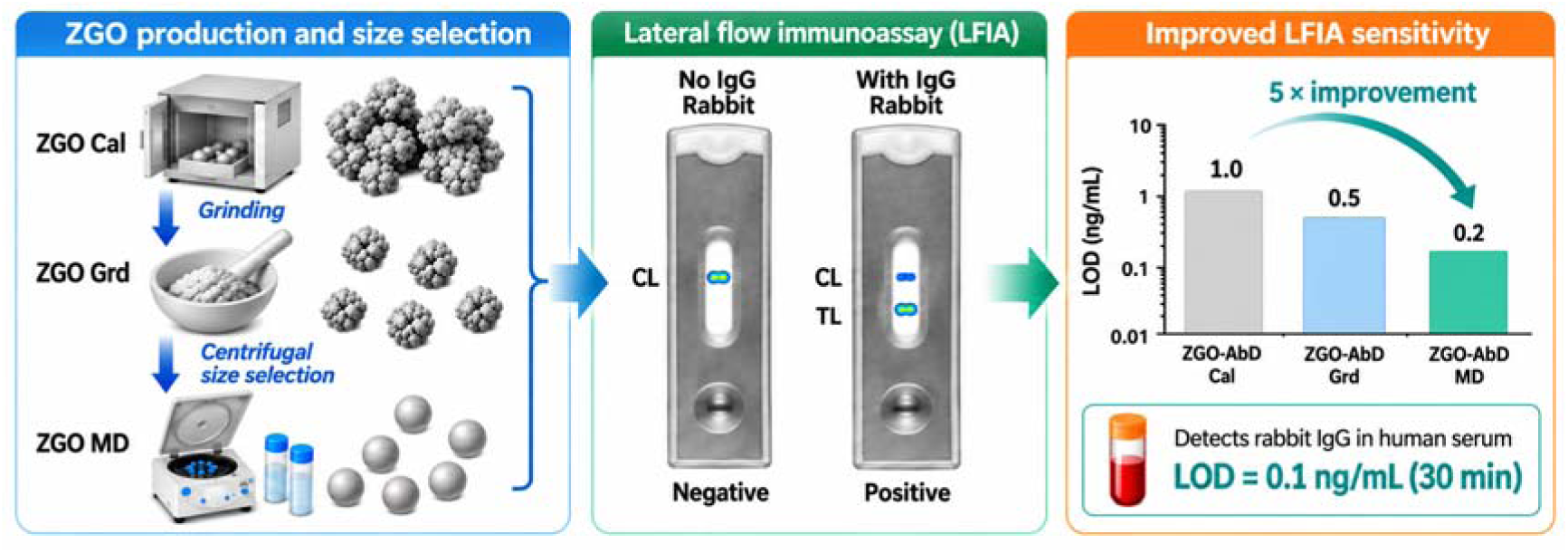

## 1. Introduction

Rapid and decentralized analytical methods are becoming increasingly important for the detection of infectious diseases, environmental contaminants, and clinically relevant biomarkers^1,2^. The COVID-19 pandemic, in particular, highlighted the need for diagnostic technologies that combine analytical sensitivity with ease of use, portability, low cost, and rapid time-to-result^3,4^. In this context, flow-strip assays, particularly membrane-based lateral flow immunoassays (LFIAs), have emerged as effective platforms for point-of-care and field applications^5,6,7^. These assays can provide results within minutes without requiring sophisticated instrumentation or centralized laboratory infrastructure^8,9^. Their simplicity and scalability have enabled their widespread use for the rapid detection of viral antigens, antibodies, toxins, and a broad range of other biomolecular targets^10^.

Despite these advantages, achieving high analytical sensitivity remains a major challenge for conventional flow-strip assays^11^. Most commercially available platforms rely on colored tests using gold nanoparticles (AuNPs) as detection labels. AuNPs offer excellent colloidal stability, relatively straightforward surface functionalization, and intense visible coloration^12,13^. However, their detectability is ultimately limited by the optical contrast that can be generated at low target concentrations^14,15^. When only a small amount of labelled complexes accumulates at the test line, the resulting signal can become difficult to distinguish from the background, leading to less reliable visual interpretation and relatively high limit of detection (LOD)^16,17^. Consequently, considerable efforts have been devoted to developing alternative optical labels capable of providing higher signal-to-background ratios and, thereby, improved assay sensitivity^18^.

Persistent luminescence nanoparticles (PLNPs) represent a particularly attractive alternative^19,20^. Unlike conventional fluorescent labels, PLNPs continue to emit light after the excitation source has been removed^21^. This temporal separation between excitation and emission provides an intrinsic strategy for reducing optical background arising from the sample matrix and the device substrate^22^. Persistent luminescence can therefore improve the signal-to-background ratio and facilitate the detection of low analyte concentrations^23,24,25,26^. However, the analytical performance of PLNP-based assays is not determined solely by the intrinsic luminescence properties of the material^27^. Particle size, aggregation state, surface chemistry, dispersibility, and colloidal stability can also influence nanoparticle transport and accumulation within a porous membrane and, consequently, directly affect the analytical response of a flow-strip device^28^.

Among persistent luminescent materials, chromium-doped zinc gallate nanoparticles (ZnGa_2_O_4_:Cr^3+^) are particularly promising optical labels for bioanalytical applications^29^. The ZnGa_2_O_4_ host provides a stable inorganic lattice, while Cr^3+^ ions act as luminescent centers ^30,31^. These nanoparticles can also be surface-functionalized with biomolecules, enabling their incorporation into immunoassays and other detection systems based on specific molecular interactions^32^. Previous work from our laboratory demonstrated the potential of ZnGa_2_O_4_:Cr^3+^ nanoparticles as highly sensitive optical labels for immunoassays^33^. In an ELISA format, antibody-functionalized ZnGa_2_O_4_:Cr^3+^ nanoparticles enabled antigen detection at concentrations in the picogram-per-milliliter range, with a limit of detection of approximately 6 pg.mL^-1^ and a substantial sensitivity improvement compared with a commercial ELISA^33,34^. These findings established the potential of ZnGa_2_O_4_:Cr^3+^ nanoparticles for ultrasensitive bioanalytical detection^35^.

However, translating the performance of PLNPs from conventional microplate assays to a flow-strip format introduces additional physicochemical and analytical constraints^28^. In an ELISA, labelled complexes are formed and detected under relatively controlled conditions, whereas a flow-strip assay requires nanoparticles to migrate rapidly and reproducibly through a porous membrane^36,37^. The nanoparticles must therefore remain sufficiently dispersed during migration, interact efficiently with immobilized immunoreagents, and accumulate at the test line without causing excessive nonspecific retention or aggregation^38,39^. As a result, nanoparticle characteristic properties that may have only a limited impact in a conventional immunoassay can become critical determinants of sensitivity in a flow-based device^40^.

To the best of our knowledge, the influence of post-synthesis nanoparticle processing on the analytical performance of LFIA platforms remains relatively underexplored. Nanoparticles are rarely used directly after synthesis; thermal treatments, mechanical processing, purification, washing, and centrifugation are commonly applied to achieve the desired structural, morphological, or colloidal properties^41^. These operations can substantially modify the physical state of a nanoparticle suspension without necessarily altering its chemical composition^42^. For example, calcination can affect crystallinity, defect populations, surface structure, and persistent luminescence properties^43^. Mechanical milling can modify aggregates and their apparent hydrodynamic size, whereas centrifugation can selectively remove larger aggregates or separate particle populations according to their sedimentation behavior^44^. Such modifications can subsequently affect nanoparticle dispersion, membrane transport, capture efficiency, and optical signal generation.

From an analytical perspective, these effects are particularly important because the limit of detection of a flow-strip assay arises from the combined contribution of multiple processes and is not solely governed by the intrinsic brightness of the optical label^45^. A nanoparticle exhibiting strong luminescence may nevertheless fail to provide optimal analytical sensitivity if it aggregates, migrates inefficiently through the membrane, or accumulates poorly at the test line^46^. Conversely, a post-treatment strategy that improves colloidal dispersion or membrane transport may enhance the experimentally accessible signal without necessarily increasing the intrinsic luminescence of the nanoparticles. Establishing this relationship is therefore essential for the rational optimization of persistent luminescent nanoparticle-based flow-strip assays.

In this work, we investigated the influence of post-treatment of ZnGa_2_O_4_:Cr^3+^ PLNPs on the analytical performance of a flow-strip immunoassay. Rather than treating nanoparticle preparation as a purely materials-science step, we consider post-treatment as an analytical parameter that may affect assay sensitivity. Different nanoparticle processing strategies, including thermal treatment, mechanical milling, and centrifugation-based separation, were investigated and correlated with the physicochemical properties of the nanoparticles, their colloidal behavior, membrane migration, and luminescence response. Their effects on the migration and immobilization at the test (and control) lines were subsequently evaluated to determine how nanoparticle processing translates into differences in analytical signal and limit of detection.

## 2. Materials and methods

### 2.1. Materials

Zinc nitrate hexahydrate (>99%), gallium oxide (99.999%), and chromium (III) nitrate nonahydrate (99.9%) were obtained from Alfa Aesar, Karlsruhe, Germany. Ammonia solution (30 wt%) and hydrochloric acid were sourced from Carlo Erba. Nitric acid (70 wt%), phosphate-buffered saline (PBS), and human serum were procured from Sigma Aldrich. Monoclonal Anti-Rabbit IgG (γ-chain specific) antibody (R1008), IgG from rabbit serum fraction (I8140), antirabbit IgG (whole molecule)-biotin antibody produced in goat (B8895) and anti-mouse IgG1 (γ-chain specific) antibody produced in rabbit (SAB3701169) were obtained from Sigma Aldrich. Biotin-PEG-NHS (MW: 3145 g mol^-1^) was from Iris Biotech GmbH. All reagents were used as received without further purification.

### 2.2. Synthesis and Post-Treatment of ZnGa_2_O_4_:Cr^3+^ Nanoparticles

Chromium-doped zinc gallate nanoparticles (ZnGa_2_O_4_:Cr^3+^, hereafter referred to as ZGO) were synthesized using a hydrothermal route followed by thermal treatment^26,25^ (Figure 1). First, 1.675 g of gallium oxide (Ga_2_O_3_, 8.94 mmol) was dispersed in 10 mL of 35% nitric acid (HNO_3_). The resulting suspension was transferred into a Teflon-lined stainless-steel autoclave and heated at 150 °C for 3 days to promote the formation of a gallium nitrate precursor solution.

**Figure 1.**
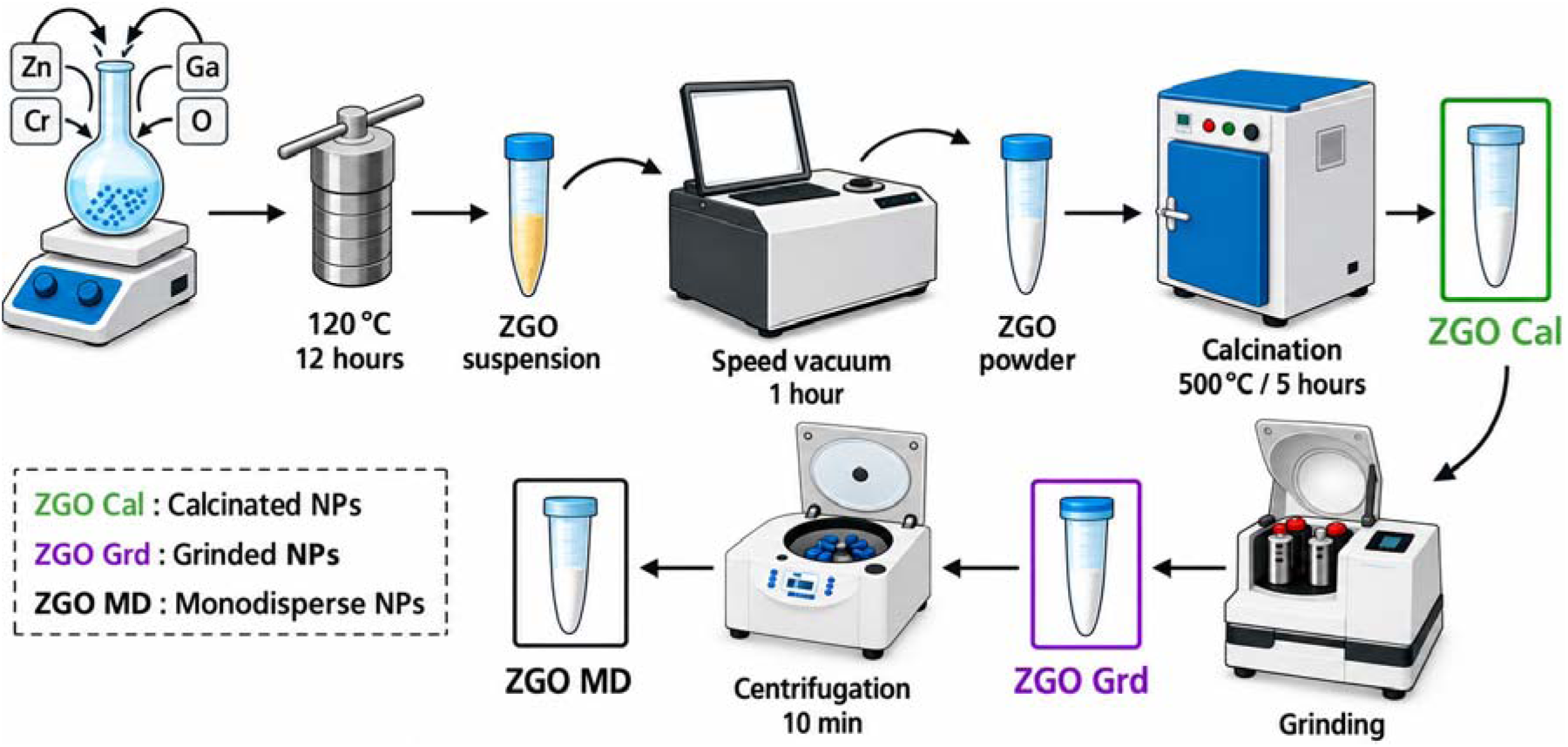
Representation of the complete synthesis of ZGO nanoparticles.

On the third day, a second precursor solution was prepared by dissolving 0.016 g of chromium(III) nitrate nonahydrate (Cr(NO_3_)_3_·9H_2_O, 0.04 mmol) and 2.668 g of zinc nitrate hexahydrate (Zn(NO_3_)_2_·6H O, 8.97 mmol) in 10 mL of deionized water. This solution was then added to the previously prepared gallium precursor solution under continuous stirring. The pH of the resulting mixture was adjusted to 7.5 by dropwise addition of approximately 8 mL of ammonia solution. The suspension was subsequently stirred at room temperature for 3 h.

The resulting mixture was transferred to a Teflon-lined stainless-steel autoclave and subjected to a second hydrothermal treatment at 120 °C for 12 h. After cooling to room temperature, the resulting suspension was washed twice with deionized water and once with ethanol by centrifugation at 5000 rpm for 10 min. Following the final centrifugation step, the supernatant was discarded and the recovered solid was dried at 60 °C for 1 h.

The dried white powder was subsequently subjected to a thermal treatment at 500 °C for 5 h. The resulting material, referred to as ZGO Cal, was used as the starting material for the subsequent post-treatment procedures.

To investigate the effect of mechanical post-treatment on the physicochemical and colloidal properties of the nanoparticles, ZGO Cal was mechanically milled for 1 h in a 5 mM aqueous hydrochloric acid (HCl) solution. The resulting suspension was referred to as ZGO Grd. This treatment was performed to modify the aggregation state and dispersion characteristics of the particles prior to their use in flow-strip assays.

A further fractionation step was performed on the ZGO Grd suspension to obtain a nanoparticle population with a reduced hydrodynamic size. The suspension was centrifuged at 4600 rpm for 10 min. Under these conditions, larger and/or more strongly aggregated particles were preferentially removed by sedimentation, while the supernatant was enriched in smaller and better-dispersed nanoparticles.

The supernatant fraction, corresponding to a nanoparticle population with an average hydrodynamic diameter of approximately 100 nm, as determined by DLS, was collected and designated ZGO MD (monodisperse). This fraction was maintained as a suspension for subsequent physicochemical characterization and analytical experiments.

Overall, the nanoparticle preparation strategy consisted of sequential synthesis, thermal treatment, mechanical milling, and centrifugal fractionation, yielding three ZGO materials with distinct post-treatment histories: ZGO Cal, obtained after thermal treatment; ZGO Grd, obtained after mechanical milling of ZGO Cal; and ZGO MD, obtained by centrifugal fractionation of the ZGO Grd suspension. This approach enabled the effect of nanoparticle post-treatment and colloidal state on membrane transport and flow-strip analytical performance to be systematically investigated.

### 2.3. Functionalization of ZGO Nanoparticles

The functionalization of ZGO-OH nanoparticles to obtain antibody-functionalized ZGO-AbD nanoparticles was carried out in two steps^33^ (Figure 2). The first step involved the preparation of ZGO-PEG-Biotin nanoparticles from ZGO-OH, while the second step consisted in the sequential coupling of avidin and biotinylated detection antibodies, followed by bovine serum albumin (BSA) blocking to obtain the final ZGO-AbD nanoparticles. Unless otherwise stated, all washing steps were performed by centrifugation at 14,000 × g for 15 min.

**Figure 2.**
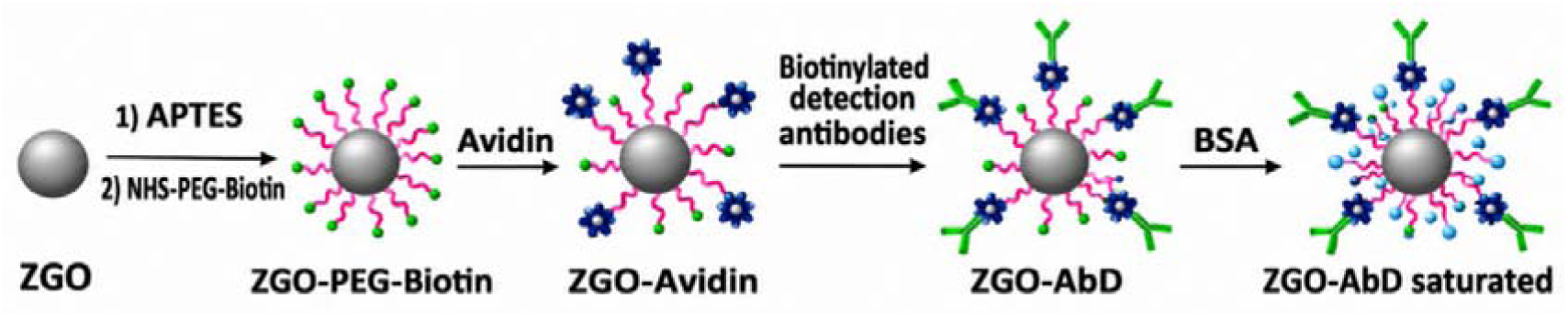
Representation of the multi-step functionalization of ZGO

First, ZGO-OH nanoparticles were amine-functionalized to obtain ZGO-NH_2_ nanoparticles. Briefly, 5 mg of ZGO-OH were dispersed in 2 mL of DMF to obtain a suspension at a concentration of 2.5 mg.mL^-1^, followed by sonication for 2 min. APTES was then added at a final concentration of 1% (v/v), and the suspension was maintained under vigorous magnetic stirring for 6 h at room temperature. The resulting ZGO-NH_2_ nanoparticles were washed three times with DMF to remove excess APTES.

The aminated nanoparticles were subsequently functionalized with PEG-biotin. For this purpose, 5 mg of ZGO-NH_2_ were redispersed in 2 mL of DMF to obtain a concentration of 2.5 mg. mL^-1^. NHS-PEG-Biotin (30 mg) was then added to the suspension. The mixture was sonicated for 1 min and subsequently stirred overnight at 50 °C in an oil bath equipped with a condenser. The resulting ZGO-PEG-Biotin nanoparticles were washed three times with DMF to remove unreacted NHS-PEG-Biotin and stored at 4 °C until further use.

The second functionalization stage consisted of avidin coupling to the biotinylated nanoparticles. Briefly, 1 mg of ZGO-PEG-Biotin was washed twice with phosphate-buffered saline containing 0.05% Tween 20 (PBST) and subsequently redispersed in 1 mL of PBST. Avidin (10 μL, corresponding to 100 μg) was then added to the nanoparticle suspension, and the mixture was stirred for 1 h at room temperature. The resulting ZGO-Avidin nanoparticles were washed three times with PBST to remove unbound avidin and redispersed in 1 mL of PBST, yielding a suspension at 1 mg. mL^-1^.

Biotinylated detection antibodies were subsequently coupled to the ZGO-Avidin nanoparticles through avidin–biotin interactions. Biotinylated goat anti-rabbit IgG (50 μL, corresponding to 100 μg of antibody) was added to the ZGO-Avidin suspension, and the mixture was stirred for 1 h at room temperature. The resulting ZGO-AbD nanoparticles were washed three times with PBST to remove unbound antibodies.

Finally, the ZGO-AbD nanoparticles were blocked with BSA to minimize nonspecific interactions. Briefly, 1 mg of ZGO-AbD was centrifuged and redispersed in 1 mL of 1% (w/v) BSA solution. The suspension was stirred for 1 h at room temperature and subsequently centrifuged once. After removal of the supernatant, 100 μL of PBST were added to obtain a concentrated ZGO-AbD suspension at 10 mg.mL^-1^. The BSA-blocked ZGO-AbD nanoparticles were stored at 4 °C until use.

### 2.4. Characterization of ZGO Nanoparticles

The hydrodynamic diameter, polydispersity index (PDI), and zeta potential of the different ZGO nanoparticle formulations were determined after processing the data obtained with a Zetasizer Nano ZS (Malvern Instruments, UK). The instrument was equipped with a helium-neon laser operating at 632.8 nm with a nominal output power of 5 mW, and measurements were performed at a 173° scattering angle. For hydrodynamic size measurements, the nanoparticles were dispersed in a 5 mM HCl aqueous solution, whereas a 20 mM NaCl solution was used as the dispersing medium for zeta potential measurements. Samples were analyzed at a concentration of 0.2 mg mL^-1^.

Transmission electron microscopy (TEM) (Philips CM200 microscope) was used to investigate the size, morphology, and crystalline structure of the ZGO nanoparticles. TEM measurements were performed at an acceleration voltage of 200 kV. Samples corresponding to ZGO Cal, ZGO Grd, and ZGO MD, as well as the functionalized ZGO-PEG-Biotin and ZGO-AbD nanoparticles, were prepared at a concentration of 1 mg mL^-1^ in distilled water prior to analysis.

Fourier transform infrared (FTIR) spectroscopy was employed to monitor the chemical modifications occurring at the nanoparticle surface during the successive functionalization steps. FTIR measurements were performed using an IRAffinity-1 FTIR spectrometer (Shimadzu) in transmission mode. Samples were prepared at a concentration of 10 mg mL^-1^ in DMF, and spectra were recorded at room temperature over the 450-4000 cm^-1^ wavenumber range. Before each measurement, the spectrum of the corresponding sample medium was acquired and used as the background reference.

The excitation and emission spectra of functionalized and nonfunctionalized ZGO nanoparticles were recorded using a Varian Cary Eclipse fluorescence spectrophotometer. Samples were prepared at a concentration of 0.2 mg mL^-1^. These measurements were performed to assess the luminescence properties of the nanoparticles and to evaluate the effect of the successive functionalization steps on their optical response.

Persistent luminescence decay curves were collected using a photon-counting device (Biospace camera, Biospace Lab, France) following UV excitation at 254 nm for 1 min. The resulting afterglow signals were subsequently analyzed using the M3 Vision software to evaluate the luminescence response of the different ZGO nanoparticles.

### 2.5. Optimizations and LFIA Assays

The integration of persistent luminescent nanoparticles into the LFIA format was performed using ZGO-AbD nanoparticles, functionalized with a goat antirabbit IgG detection and capture antibodies for the detection of rabbit IgG (used as model antigen) using a sandwich immunoassay format (Figure 3). LFIA strips were prepared on nitrocellulose membranes with a test line (TL) and a control line (CL). A biodot dispensing system was used to dispense the monoclonal antirabbit-IgG (R1008) capture antibody at the test line ^47,48^ (Figure 3). The CL was prepared by dispensing rabbit anti-mouse IgG1 (γ-chain-specific) antibodies (SAB3701169), which serve as capture antibodies for the ZGO-AbD nanoparticles functionalized with biotinylated goat anti-rabbit IgG (whole molecule) antibodies (B8895). The interaction between the goat anti-rabbit IgG antibodies and the rabbit-derived antibodies immobilized on the CL enables nanoparticle retention and produce a persistent luminescence signal. Rabbit IgG solutions were prepared in the migration buffer at concentrations of 0, 0.5, 1, 5, 10, 50, 100, 500, and 1000 ng mL^-1^, with 0 ng mL^-1^ used as the negative control. For each assay, 100 μL of rabbit IgG solution were mixed with 100 μL of ZGO-AbD (0.2 mg. mL^-1^) suspension in individual wells of a 96-well plate and incubated prior to migration to allow formation of the nanoparticle-analyte complexes. LFIA strips were then immersed in the wells, and the samples were allowed to migrate through the nitrocellulose membrane. Unless otherwise specified, the migration time was 30 min. Following migration, the strips were irradiated with 254 nm UV light for 1 min, and the persistent luminescence signal was recorded after the end of the excitation using an Optima camera (Biospace Lab, France). Image acquisition and signal analysis were performed using M3Vision and Microsoft Excel. The analytical response was expressed as the ratio between the luminescence intensity measured at the test and control lines (TL/CL).

**Figure 3:**
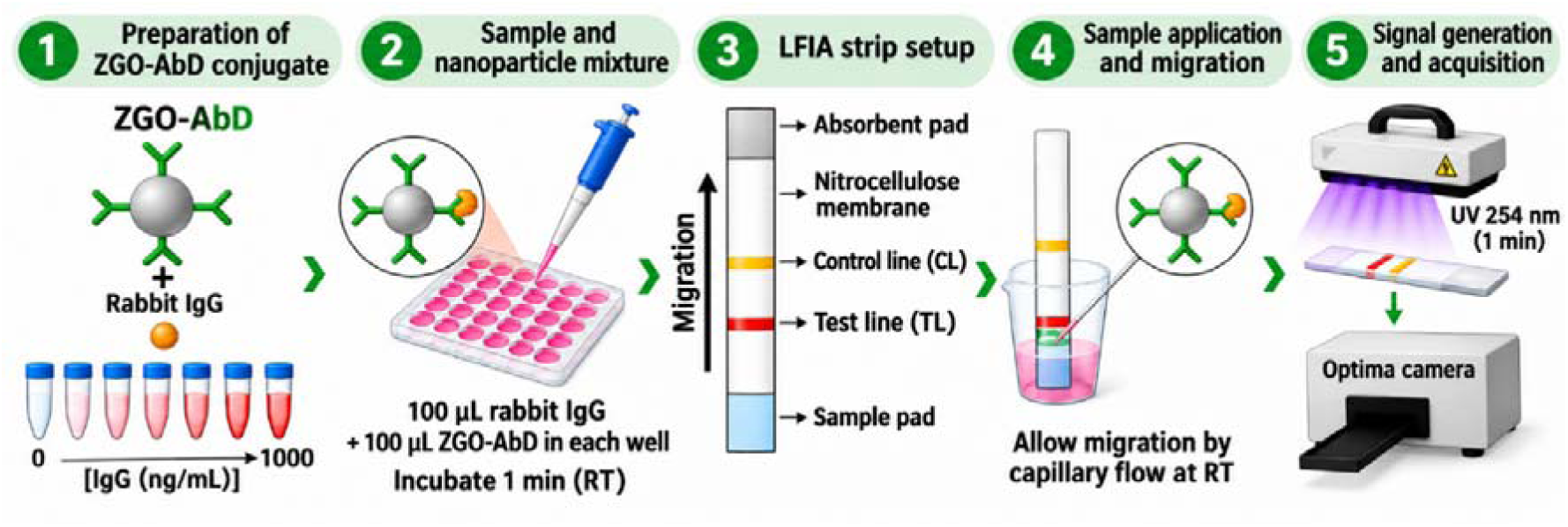
Protocol used for the LFIA assay (RT: room temperature).

The migration buffer was optimized in two sequential steps. All buffers were prepared using PBS as the base medium. First, the concentrations of Tween 20 and BSA were varied, resulting in five formulations. The formulation selected from this first screening was subsequently used as the base formulation for optimization of NaCl and sucrose concentrations. The complete set of migration buffer formulations evaluated is summarized in Table S1. During buffer optimization, the concentration of ZGO-AbD Cal was fixed at 0.2 mg mL^-1^, the migration time at 30 min, and the signal acquisition time at 5 min. Following selection of the optimal migration buffer, the concentration of ZGO-AbD Cal was optimized by comparing 0.1, 0.2, and 0.4 mg mL^-1^. Three independent replicates were performed for each concentration using the optimized migration buffer, a migration time of 30 min, and an acquisition time of 5 min. For each replicate, ten rabbit IgG (used as model target antigen) concentrations ranging from 0 to 1000 ng mL^-1^ were tested. The ZGO-AbD concentration providing the most consistent analytical response and the clearest concentration-dependent variation in the TL/CL ratio was selected for subsequent experiments.

The analytical performance of the three functionalized nanoparticle formulations, ZGO-AbD Cal, ZGO-AbD Grd, and ZGO-AbD MD, was subsequently compared under the optimized assay conditions. Three independent replicates were performed for each nanoparticle formulation using rabbit IgG concentrations ranging from 0 to 1000 ng mL^-1^. Calibration curves were generated from the mean TL/CL values obtained from the three replicates. The limit of detection (LOD) was determined from the negative-control response according to *LOD =* 3 *SD/S*, with SD is the standard deviation of different blank samples (SD) and S is the slope of the calibration curve^49,50^. The nanoparticle formulation exhibiting the lowest LOD was selected for further optimization. The migration time was subsequently evaluated at 5, 15, and 30 min, while keeping the other assay parameters constant. The effect of migration time on the TL/CL response and LOD was evaluated under these conditions. Finally, the influence of the biological matrix was investigated by performing model antigen rabbit IgG assays in PBS and in human serum. Rabbit IgG solutions were prepared at different concentrations in human serum and analyzed using the selected ZGO-AbD formulation and optimized assay conditions. The analytical response and LOD obtained in serum were compared with those obtained in the migration buffer to assess the effect of the biological matrix on assay performance.

### 2.6. Storage of ZGO-AbD Nanoparticles

The ability of the functionalized ZGO-AbD MD nanoparticles to be stored at 4°C in the migration buffer was evaluated over a 15-day period by monitoring their migration behavior and persistent luminescence using LFIA strips containing a control line only. The migration buffer was composed of PBS, 0.5% (v/v) Tween 20, 2% (w/v) BSA, 1% (w/v) NaCl, and 3% (w/v) sucrose.

The ZGO-AbD MD nanoparticles were dispersed in the migration buffer at a concentration of 0.2 mg mL^-1^ and stored at 4 °C throughout the stability study. For each assay, 100 μL of the stored nanoparticle suspension was directly applied to an LFIA strip and allowed to migrate for 30 min by capillary flow through the nitrocellulose membrane. Following migration, the strips were irradiated with 254 nm UV light for 1 min, and the persistent luminescence signal was recorded for 3 min.

Stability was evaluated on days 1, 4, 8, and 15, with three independent replicates performed at each time point. The intensity of the control line was used as the analytical response to assess the preservation of nanoparticle migration and luminescence performance during storage.

### 2.7. Statistical Analysis

Data are presented as mean ± standard deviation (SD) from at least three independent experiments. Statistical differences between experimental groups were assessed using an unpaired Student’s *t*-test, unless otherwise stated. A p-value < 0.05 was considered statistically significant.

## 3. Results and Discussion

### 3.1. Synthesis and Physicochemical Characterization of ZGO Nanoparticles

ZGO nanoparticles were prepared by hydrothermal synthesis followed by calcination at 500 °C for 5 h. The resulting material, denoted ZGO Cal, was subsequently subjected to two successive post-treatment steps designed to control its aggregation state. Mechanical grinding for 1 h in 5 mM HCl yielded ZGO Grd, whereas subsequent selective centrifugation of this suspension enabled the recovery of a fraction enriched in objects with a lower hydrodynamic size, designated ZGO MD (Figure 1).

The morphology and aggregation state of the three nanoparticle populations were examined by transmission electron microscopy (Figure 4A). In all three samples, inorganic nanoparticles with an overall spherical morphology were observed, with primary particles predominantly ranging from approximately 5 to 20 nm.

**Figure 4.**
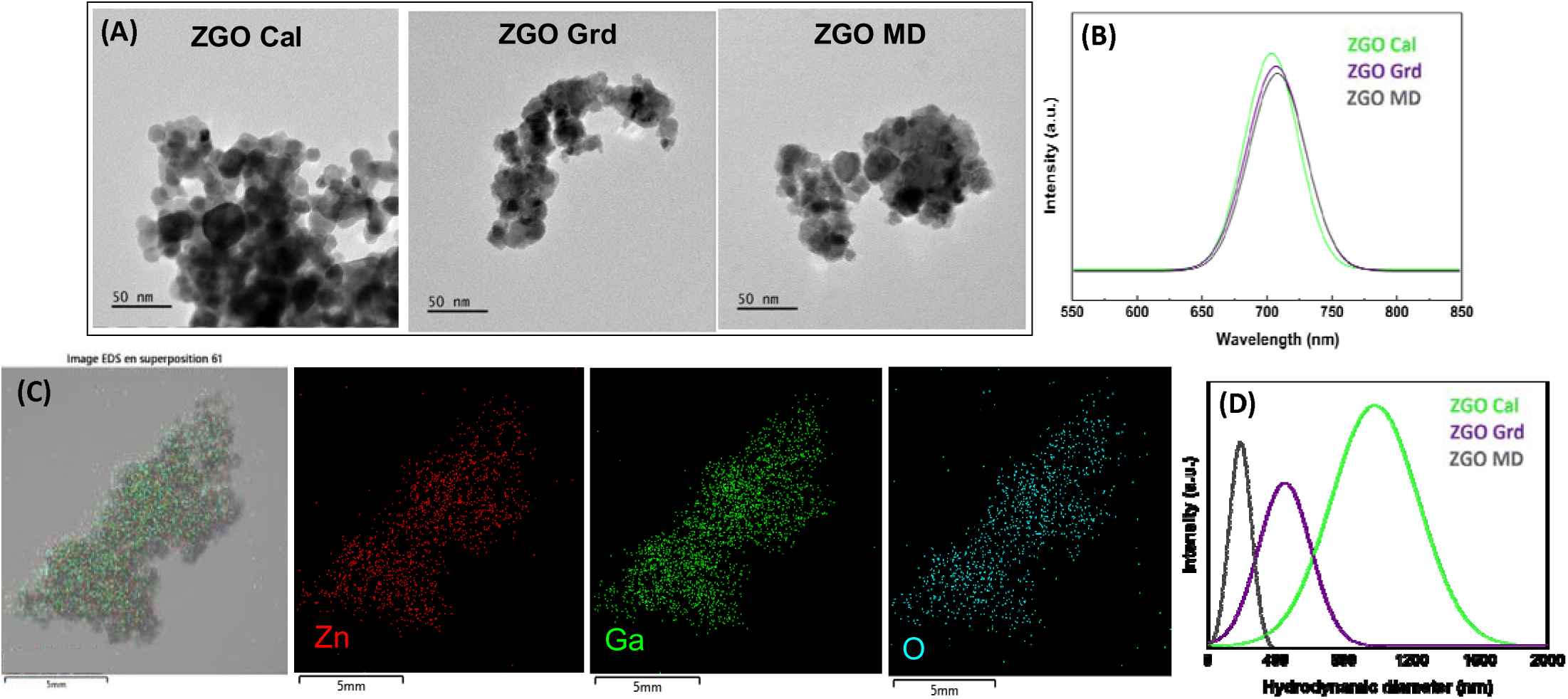
(A) TEM images of ZGO particles (B) Emission spectrum of ZGO particles (C) STEM-EDX ZGO component mapping and (D) Hydrodynamic diameter of ZGO particles measured by DLS.

Elemental mapping by scanning transmission electron microscopy-energy-dispersive X-ray spectroscopy (STEM-EDX; Figure 4C) confirmed the presence of Zn, Ga, and O, corresponding to the major constituents of the ZGO matrix. Cr was not clearly resolved in the EDX maps, which is likely related to its low concentration in the doped material. To further support the presence of Cr^3+^ in the three prepared ZGO samples, their emission spectra were recorded (Figure 4B). All three samples exhibited a characteristic emission band cantered at approximately 700 nm, consistent with the ^2^E → ^4^A_2_ transition of Cr^3+^ ions in the ZnGa_2_O_4_ host lattice^51,52^. The observation of this characteristic Cr^3+^ emission in all three samples supports the incorporation of Cr^3+^ as the luminescent activator and confirms that the persistent-luminescence properties were retained after the different post-synthesis treatments.

DLS measurements provided complementary information on the hydrodynamic behavior of the nanoparticles (Figure 4D). The mean hydrodynamic diameter decreased substantially following the post-treatment steps, from 864 ± 66 nm for ZGO Cal (PDI = 0.5) to 385 ± 5 nm for ZGO Grd (PDI = 0.2) and finally to 141 ± 3.8 nm for ZGO MD (PDI = 0.1). This evolution quantitatively confirms that mechanical grinding substantially decreases the contribution of large aggregates, whereas subsequent centrifugation provides an additional selection toward a more homogeneous population. The concomitant decrease in PDI further indicates a reduction in hydrodynamic heterogeneity.

Overall, these results demonstrate a progressive modification of the colloidal state of the material: calcination generates a highly aggregated population, grinding reduces aggregate size, and centrifugation further gives a more colloidally stable fraction. Importantly, the sizes determined by TEM and DLS describe different physical parameters. TEM primarily reflects the dimensions of the objects observed in the dried state, whereas DLS measures the hydrodynamic diameter of particles dispersed in a aqueous phase. The large difference between the primary particle size and the hydrodynamic diameter is consistent with the presence of associated nanoparticles, as also observed by TEM.

### 3.2. Effect of Post-Treatment on Persistent Luminescence Properties

The effect of post-treatment on the optical properties of the nanoparticles was subsequently evaluated by recording the luminescence of ZGO Cal, ZGO Grd, and ZGO MD suspensions following UV excitation at 254 nm for 1 min (Figure 5). All three materials exhibited a time-dependent decay after removal of the excitation source, confirming that persistent luminescence was retained after the different processing steps^53^.

**Figure 5.**
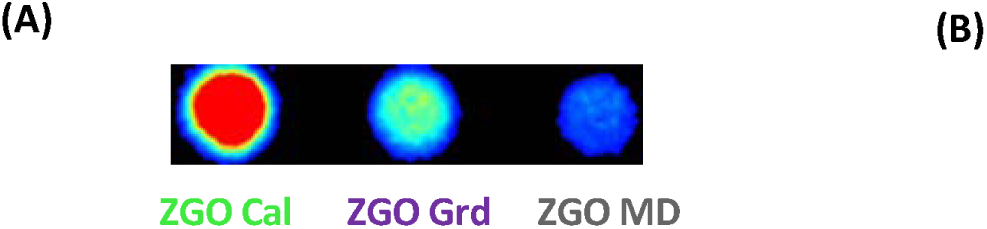
(A) Persistent Luminescence decay over 5 minutes and (B) the total integrated signal of ZGOs (bar diagram). Results represent the mean ± standard deviation (n = 3, experiments performed in triplicate). **p < 0.01; ***p < 0.001.

However, substantial differences in signal intensity were observed. ZGO Cal exhibited the highest signal both at the beginning of the acquisition and throughout the 300 s recording period. The luminescence intensity of ZGO Grd was approximately fivefold lower than that of ZGO Cal, whereas ZGO MD exhibited the lowest overall intensity. Integration of the luminescence signal over the 300 s acquisition window confirmed the same trend, ZGO Cal > ZGO Grd > ZGO MD, with a statistically significant difference between ZGO Grd and ZGO MD. The higher intensity observed for ZGO Cal is consistent with the effect of calcination on crystallization of the ZGO matrix. Thermal treatment promotes the formation and reorganization of structural defects and trap states involved in the storage and delayed release of charge carriers. The recorded intensity represents the overall optical response of the suspension and may therefore depend simultaneously on the intrinsic properties of the nanoparticles and their collective organization^53^.

This distinction is particularly relevant when interpreting the decrease in signal after grinding. The reduction in hydrodynamic diameter from 864 to 385 nm was accompanied by a substantial decrease in luminescence, demonstrating that improved colloidal dispersion does not directly translate into an increased overall optical signal. Mechanical grinding may modify the local surface environment, interparticle interfaces, or defect environments involved in persistent luminescence mechanisms^54^.

The decrease in persistent luminescence intensity observed after post-treatment may be associated, at least in part, with particle size reduction. Previous studies have shown that reducing the size of persistent luminescent materials can affect their optical properties: mechanical milling was reported to accelerate luminescence decay^55^, while nanoscale persistent phosphors exhibited lower initial intensity and faster decay than their bulk counterparts^56^.

Comparison of the DLS and luminescence data thus reveals a trade-off between colloidal behavior and optical response. ZGO Cal provides the highest luminescence signal but also exhibits the largest hydrodynamic diameter and highest PDI. Conversely, ZGO MD displays a substantially more homogeneous population with a lower hydrodynamic diameter, but a reduced overall luminescence signal. This trade-off is particularly relevant for LFIA applications because the performance of a luminescent label depends not only on its intrinsic optical output but also its transport through the membrane and its ability to reach the capture line can be strongly influenced by hydrodynamic size and aggregation state^57^.

Accordingly, the properties measured in suspension alone are insufficient to identify the most suitable candidate for analytical application. A highly luminescent but more aggregated formulation may exhibit limited or heterogeneous migration, whereas a more colloidally stable population may migrate more efficiently while generating a lower local signal. The interplay between colloidal and optical properties is therefore a key parameter for selecting the best material for LFIA applications^58^.

### 3.3. Surface Functionalization and Morphological Characterization of ZGO-AbD Nanoparticles

First, the effect of surface functionalization on nanoparticle morphology, size, and dispersion state was investigated using transmission electron microscopy (TEM) images (Figure 6). The differences in dispersion state observed prior to functionalization were largely preserved following surface modification. Indeed, the nanoparticles in the ZGO-AbD samples exhibited a similar dispersion pattern on the TEM grids to that observed before functionalization, remaining grouped into relatively dense clusters. Furthermore, no noticeable changes in the size or morphology of the primary nanoparticles were observed. Taken together, these findings suggest that surface functionalization preserves both the initial morphological characteristics and the dispersion state of the nanoparticles. The STEM-EDX elemental analyses presented in Figure 6 confirm the presence of zinc (Zn), gallium (Ga), and oxygen (O) in ZGO-AbD Grd nanoparticles, consistent with the expected chemical composition of the inorganic matrix. The detection of silicon (Si) is consistent with the presence of APTES on the nanoparticle surface.

**Figure 6.**
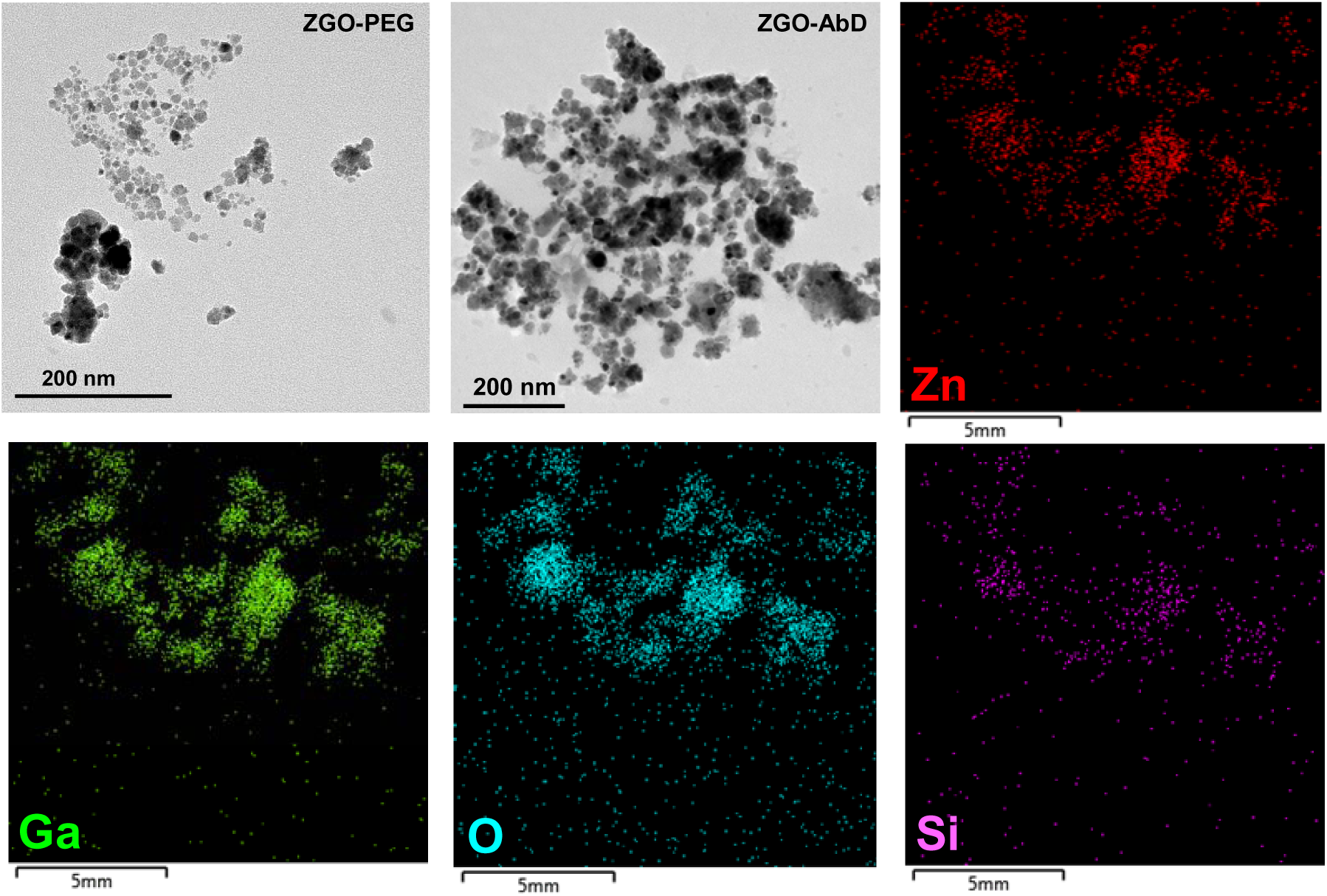
TEM images showing the morphology of functionalized ZGO-PEG Grd and ZGO-AbD Grd nanoparticles, and STEM-EDX elemental mapping of ZGO-AbD Grd nanoparticles.

To confer specific recognition of ZGO nanoparticles to rabbit IgG, their surface was modified through a sequential strategy involving the introduction of amine groups, PEG-biotin, and subsequent immobilization of avidin and biotinylated detection antibody, yielding ZGO-AbD nanoparticles (Figure 2). Surface chemical modification was monitored by FTIR (Figure S1-A). The spectrum of ZGO-OH exhibited the characteristic bands of the inorganic ZGO matrix in the low wavelength number region, including contributions associated with Zn-O and Ga-O vibrations. Following APTES treatment, additional contributions attributable to organic groups, particularly N-H and Si-CH_2_ vibrations appeared, indicating the introduction of amine functionalities at the nanoparticle surface. Subsequent reaction with NHS-PEG-Biotin and immobilization of the biomolecules resulted in additional organic vibrational contributions, including those in the C-H stretching region. The preservation of the characteristic bands of the inorganic core together with the progressive appearance of organic signatures is consistent with successive surface modification without apparent alteration of the ZGO core.

The optical properties were also evaluated before and after functionalization (Figure S1-B). The emission spectra of ZGO-OH and ZGO-AbD exhibited similar bands centered at approximately 695-700 nm, characteristic of Cr^3+^ emission in the ZGO matrix. The absence of a substantial shift following functionalization indicates that surface modification did not significantly alter the emission mechanism of the luminescent core. Preservation of these optical properties is essential for LFIA applications, in which surface functionalization must introduce biological recognition while maintaining the optical transduction capability of the nanoparticles.

Changes in zeta potential provided complementary evidence of the evolution of the nanoparticle surface (Figure S1-C). ZGO-OH exhibited different surface charge values depending on the initial nanoparticle preparation, with ZGO Cal displaying a negative charge whereas ZGO Grd and ZGO MD were positively charged. This difference may be related, at least in part, to the distinct physicochemical conditions under which the formulations were stored prior to characterization. Following PEGylation, the zeta potential approached neutrality, with values approximately between -5 and +5 mV, and became more negative after antibody immobilization. This progressive evolution is consistent with successive changes in surface composition and provides additional evidence of successful surface functionalization.

Overall, these results demonstrate that surface functionalization preserves the optical properties of the ZGO core. ZGO-AbD Cal offers the advantage of a higher optical signal but remains strongly aggregated, whereas ZGO-AbD Grd and particularly ZGO-AbD MD exhibit a more favorable organization for membrane migration. Direct comparison of these three formulations in the LFIA platform is therefore required to determine whether the improved colloidal properties obtained through grinding and centrifugation can compensate for the reduction in luminescence intensity and ultimately improve analytical performance.

### 3.4. Integration of ZGO-AbD Nanoparticles into LFIA and Optimization of Analytical Performance

ZGO-AbD nanoparticles were integrated into a sandwich-type LFIA for the detection of rabbit IgG (Figure 7). In this format, the target IgG is recognized by detection antibodies immobilized on the surface of the ZGO-AbD nanoparticles. The resulting nanoparticle-IgG complexes are subsequently captured at the test line by capture antibodies immobilized on the line. Unbound nanoparticles continue to migrate toward the control line, providing an indication of proper migration through the membrane^59^. After migration, the strips were irradiated at 254 nm for 1 min, and persistent luminescence was recorded for 5 min using the Optima imaging system. The intensities of the test and control lines were obtained from the acquired images using M3Vision software, and the analytical response was expressed as the TL/CL ratio.

**Figure 7:**
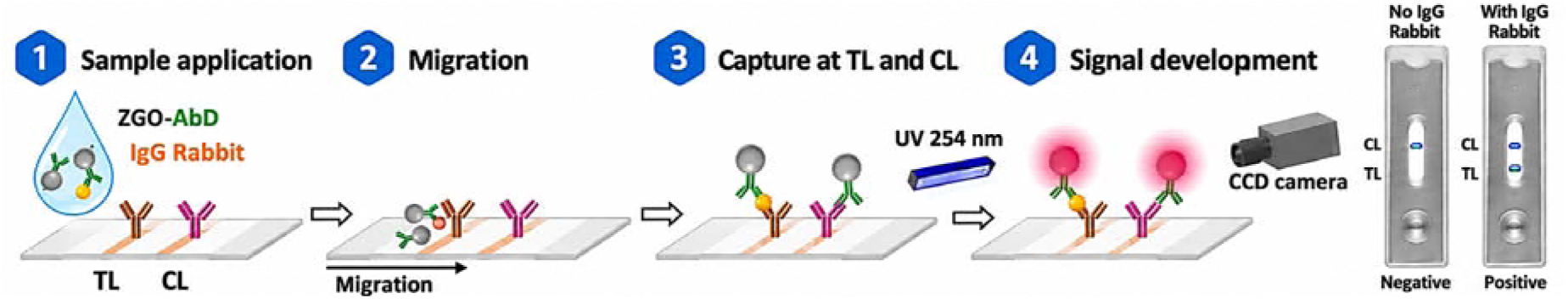
Schematic representation of the LFIA protocol for the detection of rabbit IgG using ZGO-AbD nanoparticles functionalized with biotinylated goat anti-rabbit IgG (whole molecule) antibodies. Monoclonal anti-rabbit IgG antibodies were immobilized on the TL, while rabbit anti-mouse IgG1 (γ-chain-specific) antibodies were immobilized on the CL. The schematic illustrates sample application, capillary migration, antibody-mediated capture at the TL and CL, and persistent luminescence signal acquisition following UV excitation.

#### Optimization of the Migration Buffer

The migration buffer composition is an important parameter in LFIA performance because it can simultaneously affect nanoparticle dispersion, membrane transport, and nonspecific interactions with the components of the assay. The buffer was therefore optimized by sequentially varying the concentrations of Tween-20, BSA, NaCl, and sucrose in a PBS-based formulation^60,61,62,63^.

This initial optimization was performed exclusively using ZGO-AbD Cal at a fixed concentration of 0.2 mg mL^-1^ ^55^. The migration time was fixed at 30 min, and the persistent luminescence signal was recorded 5 min after UV excitation.

First, the combined effects of detergent Tween-20 and BSA were investigated. The formulations containing 2% Tween-20 and 4% BSA (PBST2B4) and 0.5% Tween-20 and 2% BSA (PBST0.5B2) produced different responses (Table S1). The PBST2B4 formulation did not provide a clearly progressive increase in the test-line signal with increasing IgG concentration. In contrast, the formulation containing 0.5% Tween-20 and 2% BSA produced a more favorable response, with an increase of the signal at the test line at higher IgG concentrations. These results indicate that a moderate detergent concentration combined with an appropriate BSA concentration provides more favorable conditions for establishing a concentration-dependent response.

The PBST0.5B2 formulation was subsequently used as the reference condition to investigate the effects of ionic strength and sucrose. Various NaCl and sucrose concentrations were evaluated to further improve the analytical response obtained with ZGO-AbD Cal nanoparticles (Table S1 and Figure S2). In the presence of 3% sucrose, increasing the NaCl concentration to 1% resulted in a clearer concentration-dependent response. The formulation containing 0.5% Tween-20, 2% BSA, 1% NaCl, and 3% sucrose was therefore selected for subsequent experiments.

Under these conditions, the TL/CL ratio remained relatively low between 0 and 10 ng mL^-1^ IgG, with values ranging from approximately 0.68 to 0.80, and subsequently increased to 1.16, 1.43, 2.89, and 4.24 at 50, 100, 500, and 1000 ng mL^-1^, respectively. This response indicates improved discrimination between low and high analyte concentrations. A clearly detectable control line was also observed, confirming that the nanoparticles were able to effectively migrate through the membrane under the investigated conditions.

Thus, PBS containing 0.5% Tween-20, 2% BSA, 1% NaCl, and 3% sucrose was selected as the optimized migration buffer. This formulation was subsequently used for all nanoparticle concentration optimization and comparative experiments.

#### Optimization of ZGO-AbD Nanoparticle Concentration

Following optimization of the migration buffer, the effect of the ZGO-AbD nanoparticle concentration on the analytical response was investigated. This optimization was also performed using ZGO-AbD Cal as the reference nanoparticle formulation, allowing the optimal nanolabel concentration to be established before comparing the different post-synthesis treatments.

Three concentrations of ZGO-AbD Cal, 0.1, 0.2, and 0.4 mg mL^-1^, were compared using the optimized migration buffer (Figure S3). The migration time was maintained at 30 min for all conditions.

At 0.1 mg mL^-1^, the test-line signal increased progressively with increasing IgG concentration, but the overall response amplitude remained limited, reaching approximately 3.03 at 1000 ng mL^-1^. Increasing the ZGO-AbD Cal concentration to 0.2 mg mL^-1^ resulted in a stronger and more clearly concentration-dependent response, with values reaching approximately 2.15, 4.19, and 5.50 at 50, 100, and 1000 ng mL^-1^ IgG, respectively.

In contrast, increasing the nanoparticle concentration to 0.4 mg mL^-1^ did not provide any further substantial improvement at high IgG concentrations and was associated with greater variability at low and intermediate concentrations. Thus, increasing the amount of nanolabel did not result in a proportional increase in the analytical response.

Based on these results, a concentration of 0.2 mg mL^-1^ was selected for subsequent experiments, as it provided the best balance between signal amplitude, concentration-dependent response, and experimental reproducibility.

#### Effect of ZGO-AbD Post-Synthesis Processing on LFIA Performance

The influence of nanoparticle post-synthesis processing on LFIA analytical performance was subsequently investigated by comparing ZGO-AbD Cal, ZGO-AbD Grd, and ZGO-AbD MD under identical experimental conditions (Figure 8). This comparison was intended to determine whether the differences in hydrodynamic size and particle association observed after the different post-synthesis treatments translated into measurable differences in LFIA performance.

**Figure 8.**
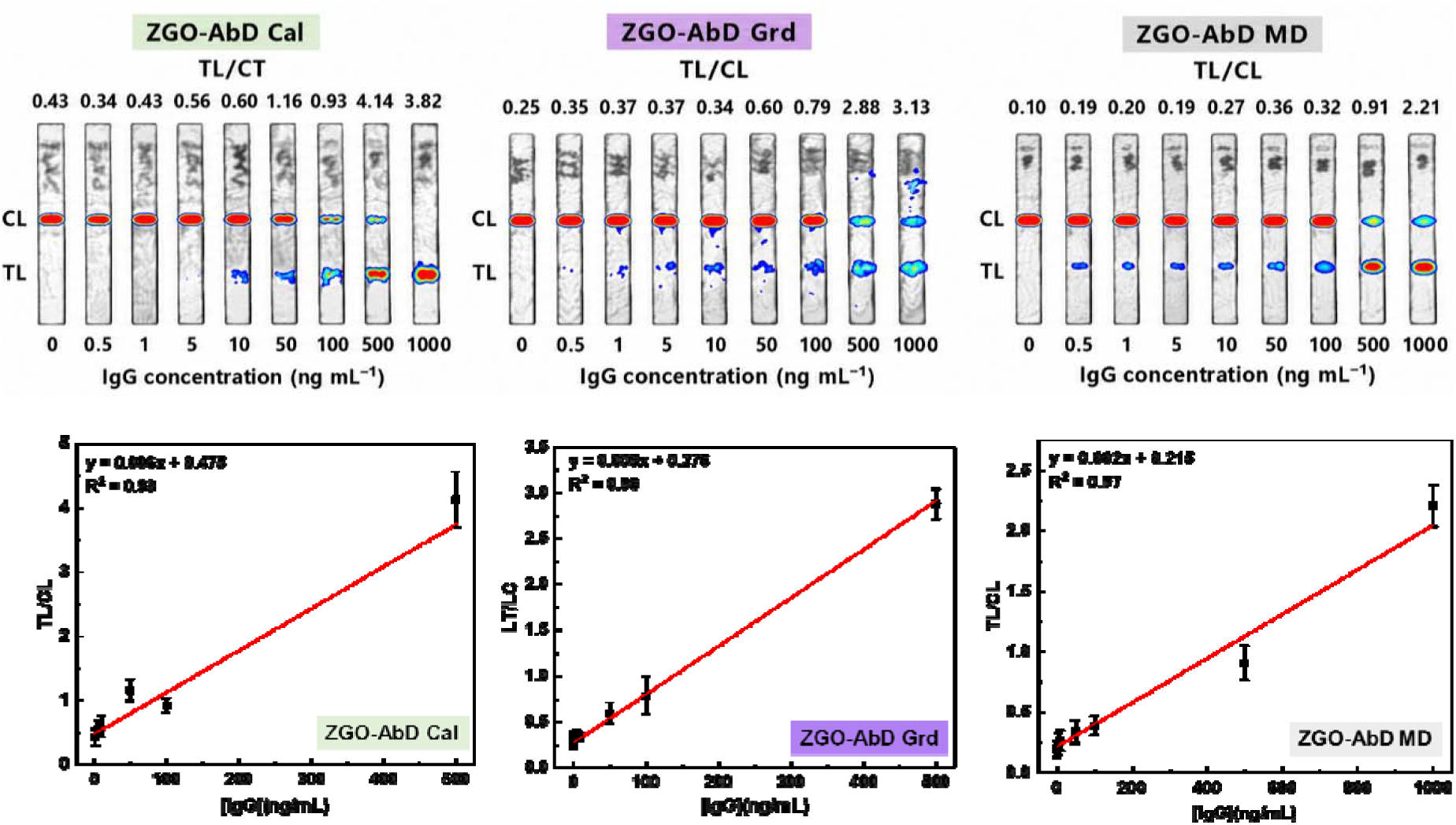
Effect of ZGO-AbD particle type on LFIA signal and LOD determination in the IgG assay using optimized conditions: PBST0.5B2NaCl 1Sucrose3, 30 min migration and [ZGO-AbD] = 0.2 mg. mL^-1^. (The images of the test strips shown in the first part of this figure were obtained by processing the raw images presented in Figure S4)

All three formulations produced concentration-dependent responses to rabbit IgG, although with different signal amplitudes. ZGO-AbD Cal generated the highest TL/CL ratios, reaching approximately 4.14 at 1000 ng mL^-1^, with an LOD of 1.0 ng mL⁻¹.

ZGO-AbD Grd produced a lower absolute response, with TL/CL ratios reaching 2.88 and 3.13 at 500 and 1000 ng mL⁻¹, respectively. Despite the lower signal intensity, its LOD improved to 0.5 ng mL^-1^.

ZGO-AbD MD exhibited the lowest TL/CL ratios in terms of absolute signal intensity, with values of approximately 0.10 - 0.27 at low analyte concentrations, 0.91 at 500 ng mL^-1^, and 2.21 at 1000 ng mL^-1^. Despite this lower response, ZGO-AbD MD provided the best analytical performance, with an LOD of 0.2 ng mL^-1^.

Comparison of these results with the physicochemical properties described above revealed an interesting relationship between nanoparticle association state and LFIA performance. ZGO-AbD Cal exhibited the highest luminescence intensity in suspension but also the largest hydrodynamic size and greatest heterogeneity. It therefore produced the strongest LFIA signal but the least favorable LOD. In contrast, ZGO-AbD MD exhibited a more hydrodynamically homogeneous population and a smaller size, while displaying a lower overall luminescence intensity in suspension.

These results demonstrate that luminescence intensity measured in suspension is not, by itself, sufficient to predict the analytical performance in LFIA. The final assay response is likely governed by the combined contribution of nanolabel optical properties, colloidal state, membrane transport, and accumulation at the capture line. Thus, controlling nanoparticle post-synthesis processing represents an important parameter for optimizing persistent-luminescent nanolabels for LFIA applications.

#### Optimization of Migration Time Using ZGO-AbD MD

ZGO-AbD MD providing the lowest (the best) LOD among the three formulations, were selected for further optimization of the assay conditions. The effect of migration time on analytical performance was investigated by comparing migration times of 5, 15, and 30 min while keeping the other experimental parameters constant (Figure S5).

A progressive improvement in sensitivity was observed with increasing migration time. The LOD was 0.8 ng mL^-1^ after 5 min, improved to 0.5 ng mL^-1^ after 15 min, and reached 0.2 ng mL^-1^ after 30 min.

This trend indicates that migration time significantly influences the analytical response under the conditions investigated. A longer migration period may allow a higher amount of the nanoparticle-IgG complexes to reach the capture region and interact with the immobilized antibodies.

A migration time of 30 min was therefore selected for subsequent experiments, providing an LOD of 0.2 ng mL^-1^ for rabbit IgG using ZGO-AbD MD.

#### Detection of Rabbit IgG used as model antigen in Human Serum

Prior to evaluating the assay in human serum, the storage stability of ZGO-AbD MD nanoparticles was assessed in the optimized migration buffer. The nanoparticles retained their ability to migrate through the nitrocellulose membrane and generate a detectable persistent luminescence signal up to at least 15 days of storage at 4 °C (Figure S6).

The performance of the optimized system was finally evaluated in a complex biological matrix by detecting rabbit IgG in human serum^64^. Experiments were performed using ZGO-AbD MD at a concentration of 0.2 mg mL^-1^, the optimized migration buffer, and a migration time of 30 min (Figure 9).

**Figure 9:**
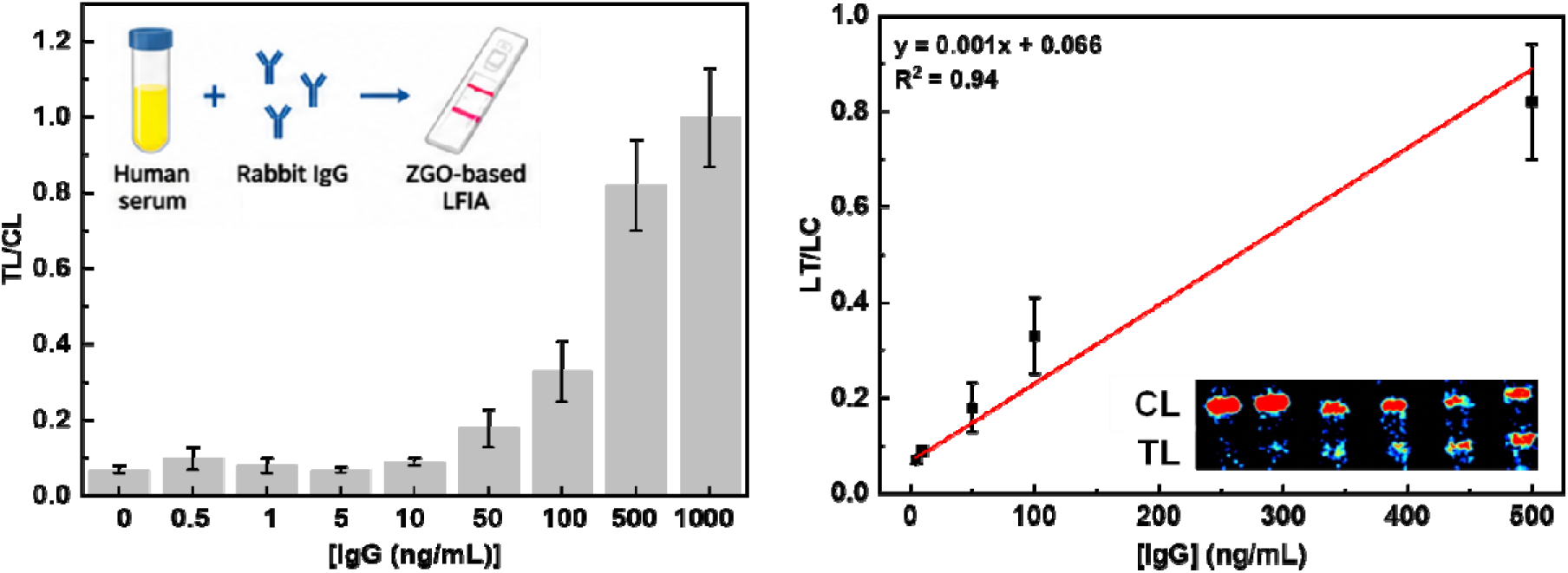
Quantification of rabbit IgG in human serum using ZGO-AbD MD after 30 min of migration.

The assay enabled the detection of rabbit IgG in human serum over the concentration range investigated, with an LOD of 0.1 ng mL^-1^ (Figure 9). This result demonstrates that ZGO-AbD MD retained their ability to generate an analytical response in a complex biological matrix.

The difference between the LOD obtained in migration buffer (0.2 ng mL^-1^) and that obtained in human serum (0.1 ng mL^-1^) should not, however, be interpreted as an intrinsic sensitivity improvement caused by the serum matrix. Nevertheless, these results demonstrate that the presence of serum did not prevent rabbit IgG detection using the ZGO-AbD MD-based LFIA under the conditions investigated.

Overall, sequential optimization of the migration buffer, nanolabel concentration, migration time and particle preparation established suitable conditions for the implementation of ZGO-AbD MD in the LFIA format. Among the three nanoparticle formulations investigated, ZGO-AbD MD provided the best analytical performance, with an LOD of 0.2 ng mL^-1^ in migration buffer after 30 min and 0.1 ng mL^-1^ in human serum. These findings highlight the importance of considering both the optical and colloidal properties of persistent-luminescent nanoparticles when designing nanolabels for LFIA applications.

### 3.5. Comparative Evaluation with Previously Reported LFIA and Persistent-Luminescence Systems

The analytical performance obtained in this study highlights the importance of controlling the physicochemical properties of the ZGO nanophosphors for their implementation as labels in LFIA. Under the optimized assay conditions, the calcined ZGO-AbD Cal nanoparticles provided an LOD of 1.0 ng mL^-1^ for rabbit IgG. Mechanical grinding reduced the LOD to 0.5 ng mL^-1^, while subsequent size selection by centrifugation further decreased the LOD to 0.2 ng mL^-1^ for ZGO-AbD MD. Thus, the overall fivefold reduction in LOD was achieved through optimization of the nanoparticle processing rather than through additional signal intensity chemistry. These results support the importance of nanoparticle dispersion and homogeneous and smaller hydrodynamic size in addition to intrinsic persistent luminescence when designing nanolabels for membrane-based assays.

**Table 1.**
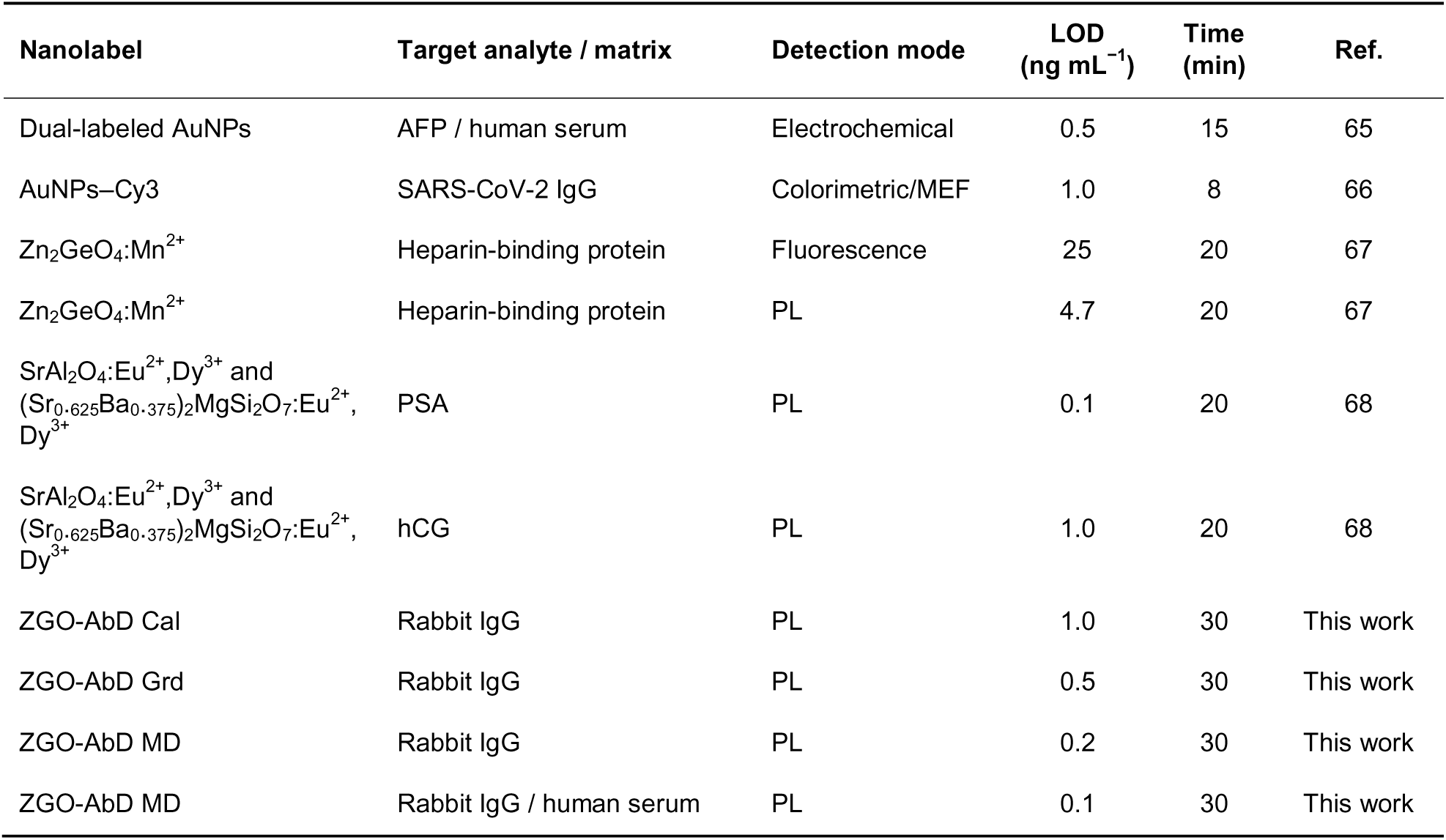
Comparison of Analytical Performance of Nanoparticle-Based Lateral Flow Immunoassays (NR: not reported, PL: persistent luminescence)

| **Nanolabel** | **Target analyte / matrix** | **Detection mode** | **LOD (ng mL<sup>−1</sup>)** | **Time (min)** | **Ref.** |
|---|---|---|---|---|---|
| Dual-labeled AuNPs | AFP / human serum | Electrochemical | 0.5 | 15 | 65 |
| AuNPs–Cy3 | SARS-CoV-2 IgG | Colorimetric/MEF | 1.0 | 8 | 66 |
| Zn<sub>2</sub>GeO<sub>4</sub>:Mn<sup>2+</sup> | Heparin-binding protein | Fluorescence | 25 | 20 | 67 |
| Zn<sub>2</sub>GeO<sub>4</sub>:Mn<sup>2+</sup> | Heparin-binding protein | PL | 4.7 | 20 | 67 |
| SrAl<sub>2</sub>O<sub>4</sub>:Eu<sup>2+</sup>,Dy<sup>3+</sup> and (Sr<sub>0</sub>.<sub>625</sub>Ba<sub>0</sub>.<sub>375</sub>)<sub>2</sub>MgSi<sub>2</sub>O<sub>7</sub>:Eu<sup>2+</sup>,Dy<sup>3+</sup> | PSA | PL | 0.1 | 20 | 68 |
| SrAl<sub>2</sub>O<sub>4</sub>:Eu<sup>2+</sup>,Dy<sup>3+</sup> and (Sr<sub>0</sub>.<sub>625</sub>Ba<sub>0</sub>.<sub>375</sub>)<sub>2</sub>MgSi<sub>2</sub>O<sub>7</sub>:Eu<sup>2+</sup>,Dy<sup>3+</sup> | hCG | PL | 1.0 | 20 | 68 |
| ZGO-AbD Cal | Rabbit IgG | PL | 1.0 | 30 | This work |
| ZGO-AbD Grd | Rabbit IgG | PL | 0.5 | 30 | This work |
| ZGO-AbD MD | Rabbit IgG | PL | 0.2 | 30 | This work |
| ZGO-AbD MD | Rabbit IgG / human serum | PL | 0.1 | 30 | This work |

Comparison with previously reported LFIA platforms further places these results within the range of highly sensitive nanoparticle-based immunoassays. Cao et al.^65^ reported an electrochemical immunochromatographic assay based on dual-labeled gold nanoparticles for the detection of alpha-fetoprotein (AFP) in human serum, with an LOD of 0.5 ng mL^-1^. Their approach combined an enzyme-functionalized gold nanoparticle probe with electrochemical detection, providing quantitative readout through an electrochemical measurement step. Although the reported LOD is comparable to that obtained here with ZGO-AbD Grd, the two platforms rely on fundamentally different signal-transduction mechanisms. In the present work, the analytical signal originates from the persistent luminescence of the nanophosphor and can be measured after removal of the excitation source, without requiring an enzymatic electrochemical readout.

Kim et al^66^ developed a dual-mode colorimetric/fluorescent LFIA for the detection of SARS-CoV-2 IgG using gold nanoparticles coupled with metal-enhanced fluorescence (MEF). Their system achieved a detection limit of 1 ng mL^-1^ within 8 min. The fluorescence enhancement relied on the immobilization of Cy3 fluorophores on gold nanoparticles and the use of PEG spacers to control the fluorophore-metal distance. This strategy illustrates the potential of engineered nanoparticle architectures to improve LFIA sensitivity, but it also requires an additional fluorescence-amplification mechanism. In contrast, the ZGO-AbD platform relies on the intrinsic persistent-luminescence properties of the ZnGa₂O₄:Cr³⁺ nanophosphor, combined with optimization of its colloidal properties and membrane transport.

Persistent-luminescence nanomaterials have also recently been investigated as alternative labels for immunochromatographic assays. Gao et al^67^ have reported Mn^2+^-doped Zn_2_GeO_4_ persistent-luminescent nanoparticles for the detection of a heparin-binding protein. Their assay achieved an LOD of 4.7 ng mL^-1^ in persistent-luminescence mode, whereas direct UV-excited fluorescence provided a detection limit of 25 ng mL⁻¹. The lower LOD obtained with the ZGO-AbD MD system in the present study indicates that the combination of ZGO persistent luminescence with controlled nanoparticle size and dispersion can provide highly sensitive analytical response under the conditions investigated here. Nevertheless, this comparison should be interpreted cautiously because the two studies used different nanophosphor compositions, target analytes, antibody systems, and assay configurations.

An especially relevant comparison is provided by Danthanarayana et al^68^, who have developed a multiplex LFIA based on two persistent-luminescent nanophosphors, SrAl_2_O_4_:Eu^2+^,Dy^3+^ and (Sr_0.625_Ba_0.375_)_2_MgSi_2_O_7_:Eu^2+^,Dy^3+^. Their approach incorporated wet milling and differential centrifugal sedimentation to obtain more uniform nanoparticles before surface functionalization and LFIA integration. The resulting multiplex assay achieved LODs of 0.1 ng mL^-1^ for prostate-specific antigen (PSA) and 1 ng mL^-1^ for human chorionic gonadotropin (hCG) using smartphone-based imaging. The similarity in the nanoparticle-processing strategy is particularly noteworthy, as both studies demonstrate that controlling particle size and dispersion can be as important as maximizing the intrinsic brightness of the phosphor. The 0.2 ng mL^-1^ LOD obtained here for rabbit IgG is therefore within the same order of magnitude as the best reported performances for persistent-luminescence-based LFIA platforms.

Taken together, these comparisons emphasize an important aspect of the present work: the brightest nanoparticle suspension does not necessarily provide the most sensitive LFIA. ZGO-AbD Cal exhibited the highest persistent-luminescence intensity in suspension but also showed the largest hydrodynamic size and strongest aggregation. Conversely, ZGO-AbD MD displayed a lower overall luminescence signal but a substantially smaller and more homogeneous hydrodynamic population, which was associated with the lowest (best) LOD among the three formulations. The analytical response therefore appears to result from the combined effects of label brightness, colloidal dispersion, membrane transport, and capture efficiency rather than from the optical intensity of the nanoparticles alone.

The performance of the ZGO-AbD MD formulation is also particularly relevant considering that its optimization did not require an additional enzymatic amplification step or a complex nanoparticle architecture. Instead, the improvement resulted primarily from controlling the post-synthesis processing of the nanophosphor, followed by surface functionalization and optimization of the LFIA operating conditions. Under the optimized conditions, ZGO-AbD MD achieved an LOD of 0.2 ng mL^-1^ after 30 min of migration in buffer, while detection in human serum yielded an LOD of 0.1 ng mL^-1^. These results demonstrate the potential of ZGO PLNPs as sensitive labels for LFIA and, more importantly, illustrate how nanoparticle processing and membrane transport can be jointly optimized to improve analytical performance.

Overall, the comparison with previously reported systems supports the competitiveness of the present ZGO-based LFIA while avoiding direct ranking across assays that differ in target, matrix, detection principle, and experimental conditions. The main contribution of this work is therefore not simply the LOD value itself, but the demonstration that controlling aggregation and hydrodynamic size can substantially improve the analytical performance of a persistent-luminescent LFIA label without compromising its optical functionality.

## 4. Conclusion

This study demonstrates that the post-synthesis processing of persistent luminescent nanoparticles is a critical parameter governing the analytical performance of lateral flow immunoassays. For Cr^3+^-doped ZnGa_2_O_4_ nanoparticles, calcination, mechanical grinding, and centrifugal size selection progressively modified the aggregation state and hydrodynamic size of the particles, with a pronounced effect on their behavior in the LFIA format.

A key finding is that the highest persistent luminescence intensity in suspension did not correspond to the best analytical performance. The calcined ZGO-AbD nanoparticles generated the strongest optical response but exhibited extensive aggregation and a detection limit of 1 ng mL^-^1. Mechanical grinding reduced the hydrodynamic size and improved the detection limit to 0.5 ng mL^-1^, whereas subsequent centrifugal selection produced a more homogeneous nanoparticle population and further reduced the detection limit to 0.2 ng mL^-1^. These results indicate that efficient membrane transport and nanoparticle accumulation at the capture line can compensate for a lower overall luminescence intensity and, therefore, should be considered together with the intrinsic optical properties of the label.

Optimization of the assay conditions further demonstrated that both nanoparticle concentration and migration time contribute to analytical performance. With ZGO-AbD MD, increasing the migration time from 5 to 15 and 30 min resulted in detection limits of 0.8, 0.5, and 0.2 ng mL^-1^, respectively. Under the optimized conditions, the system also enabled detection of rabbit IgG in human serum, with a detection limit of 0.1 ng mL^-1^.

Overall, the results establish a direct relationship between nanoparticle processing, colloidal organization, membrane transport, and analytical sensitivity. Rather than relying on additional signal intensity strategies, controlling the aggregation state and hydrodynamic size of the nanolabel provided a straightforward route to improve LFIA performance. This work therefore highlights post-synthesis processing as an important analytical design parameter for PLNPs and provides a practical framework for optimizing nanoparticle-based LFIA platforms.

## Acknowledgements

This work has received support from the investment program “France 2030” as part of the IdEx program (ANR-18-IDEX-0001) implemented by Université Paris Cité, under which the inIdEx project ICB is conducted. This research was also partially funded by the Agence Nationale de la Recherche (ANR-22-CE09-0029-01 PLEaSe). The authors thank Bruno Saubaméa and Charlotte Izabelle from Plateforme d’Imagerie Cellulaire et MOléculaire (PICMO) for their assistance with TEM imaging. The protocol schematic was initially created using the free version of BioRender. AI tools were used solely to improve the visual quality of schematic illustrations.

## References

(1) Gangadi, J. R.; Swain, K.; Pattnaik, S. Emerging Trends and Future Perspectives in Bioanalysis. In Bioanalytical Techniques; Inamuddin, Altalhi, T., Alosaimi, A., Cruz, J. N., Eds.; Wiley, 2028; pp 119–136. 10.1002/9781394314133.ch4

(2) Ngashangva, L.; Hemdan, B.; El-Liethy, M.; Bachu, V.; Minteer, S.; Goswami, P. Emerging Bioanalytical Devices and Platforms for Rapid Detection of Pathogens in Environmental Samples. Micromachines 2022, 13 (7), 1083. 10.3390/mi13071083

(3) Hassan, Y. M.; Mohamed, A. S.; Hassan, Y. M.; El-Sayed, W. M. Recent Developments and Future Directions in Point-of-Care next-Generation CRISPR-Based Rapid Diagnosis. Clin Exp Med 2025, 25 (1), 33. 10.1007/s10238-024-01540-8

(4) Alzahrani, A. J. Molecular Point-of-Care Testing for Respiratory Infections: A Comprehensive Literature Review (2006-2026). Diagnostics (Basel) 2026, 16 (6), 930. 10.3390/diagnostics16060930

(5) O’Farrell, B. Evolution in Lateral Flow–Based Immunoassay Systems. In Lateral Flow Immunoassay; Wong, R., Tse, H., Eds.; Humana Press: Totowa, NJ, 2009; pp 1–33. 10.1007/978-1-59745-240-3_1

(6) Wang, K.; Qin, W.; Hou, Y.; Xiao, K.; Yan, W. The Application of Lateral Flow Immunoassay in Point of Care Testing: A Review. Nano BioMed ENG 2016, 8 (3), 172–183. 10.5101/nbe.v8i3.p172-183

(7) Pedreira-Rincón, J.; Rivas, L.; Comenge, J.; Skouridou, V.; Camprubí-Ferrer, D.; Muñoz, J.; O’Sullivan, C. K.; Chamorro-Garcia, A.; Parolo, C. A Comprehensive Review of Competitive Lateral Flow Assays over the Past Decade. Lab Chip 2025, 25 (11), 2578–2608. 10.1039/D4LC01075B

(8) Wang, P.; Li, J.; Guo, L.; Li, J.; He, F.; Zhang, H.; Chi, H. The Developments on Lateral Flow Immunochromatographic Assay for Food Safety in Recent 10 Years: A Review. Chemosensors 2024, 12 (6), 88. 10.3390/chemosensors12060088

(9) Mousavi, S. M.; Kalashgrani, M. Y.; Gholami, A.; Omidifar, N.; Binazadeh, M.; Chiang, W.-H. Recent Advances in Quantum Dot-Based Lateral Flow Immunoassays for the Rapid, Point-of-Care Diagnosis of COVID-19. Biosensors 2023, 13 (8), 786. 10.3390/bios13080786

(10) Cassedy, A.; Parle-McDermott, A.; O’Kennedy, R. Virus Detection: A Review of the Current and Emerging Molecular and Immunological Methods. Front. Mol. Biosci. 2021, 8, 637559. 10.3389/fmolb.2021.637559

(11) Deng, Y.; Jiang, H.; Li, X.; Lv, X. Recent Advances in Sensitivity Enhancement for Lateral Flow Assay. Microchim Acta 2021, 188 (11), 379. 10.1007/s00604-021-05037-z

(12) Cordeiro, M.; Ferreira Carlos, F.; Pedrosa, P.; Lopez, A.; Baptista, P. Gold Nanoparticles for Diagnostics: Advances towards Points of Care. Diagnostics 2016, 6 (4), 43. 10.3390/diagnostics6040043

(13) Fu, Y.; Zhu, J. Current and Future Opportunities for Lateral Flow Immunoassay Strips Based on Tunable Plasmonic Properties of Gold Nanoparticles. Microchim Acta 2025, 192 (8), 501. 10.1007/s00604-025-07352-1

(14) Biswas, S.; Devakate, S.; Chavan, A.; Kapat, K. Breaking Barriers through Driving Innovation: Sensitivity Enhancement Strategies for Lateral Flow Assays. Microchim Acta 2026, 193 (1), 52. 10.1007/s00604-025-07790-x

(15) Luo, K.; Kim, H.-Y.; Oh, M.-H.; Kim, Y.-R. Paper-Based Lateral Flow Strip Assay for the Detection of Foodborne Pathogens: Principles, Applications, Technological Challenges and Opportunities. Critical Reviews in Food Science and Nutrition 2020, 60 (1), 157–170. 10.1080/10408398.2018.1516623

(16) Farka, Z.; Juřík, T.; Kovář, D.; Trnková, L.; Skládal, P. Nanoparticle-Based Immunochemical Biosensors and Assays: Recent Advances and Challenges. Chem. Rev. 2017, 117 (15), 9973–10042. 10.1021/acs.chemrev.7b00037

(17) Wang, Z.; Zhao, J.; Xu, X.; Guo, L.; Xu, L.; Sun, M.; Hu, S.; Kuang, H.; Xu, C.; Li, A. An Overview for the Nanoparticles-Based Quantitative Lateral Flow Assay. Small Methods 2022, 6 (1), 2101143. 10.1002/smtd.202101143

(18) Liu, G.; Wang, X.; Su, X.; Ji, S.; Ma, Z.; Gao, Y.; Song, X. The Development Potential of AuNPs-Based Lateral Flow Technology Combined with Other Advanced Technologies in POCT. Appl Biochem Biotechnol 2025, 197 (5), 2867–2886. 10.1007/s12010-025-05190-8

(19) Algar, W. R.; Massey, M.; Rees, K.; Higgins, R.; Krause, K. D.; Darwish, G. H.; Peveler, W. J.; Xiao, Z.; Tsai, H.-Y.; Gupta, R.; Lix, K.; Tran, M. V.; Kim, H. Photoluminescent Nanoparticles for Chemical and Biological Analysis and Imaging. Chem. Rev. 2021, 121 (15), 9243–9358. 10.1021/acs.chemrev.0c01176

(20) Rajendran, J. V.; Elahi, A.; Scully, P. Toward Next-Generation BNP/NT-proBNP Biosensors: Multiplexed Detection, Biofouling Control, and Digital Health Integration. Heart Fail Rev 2025, 31 (1), 8. 10.1007/s10741-025-10573-4

(21) Sun, S.-K.; Wang, H.-F.; Yan, X.-P. Engineering Persistent Luminescence Nanoparticles for Biological Applications: From Biosensing/Bioimaging to Theranostics. Acc. Chem. Res. 2018, 51 (5), 1131–1143. 10.1021/acs.accounts.7b00619

(22) Wang, J.; Ma, Q.; Wang, Y.; Shen, H.; Yuan, Q. Recent Progress in Biomedical Applications of Persistent Luminescence Nanoparticles. Nanoscale 2017, 9 (19), 6204–6218. 10.1039/C7NR01488K

(23) Luo, Q.; Qin, L.; Zhang, P.; Feng, B.; Ye, X.; Qing, T.; Qing, Z. A Persistent Luminescent Nanobeacon for Practical Detection of Lead Ions via Avoiding Background Interference. Analytica Chimica Acta 2022, 1198, 339555. 10.1016/j.aca.2022.339555

(24) Ferjaoui, Z.; Zimmer, C.; Matuszewska, C.; Chanéac, C.; Viana, B.; Bouzigues, C.; Scherman, D.; Mignet, N.; Richard, C. IgG Detection in Human Serum Employing Non-Functionalized Chromium Doped Zinc Gallate Nanoparticles. Next Nanotechnology 2025, 8, 100199. 10.1016/j.nxnano.2025.100199

(25) Ferjaoui, Z.; Matuszewska, C.; Liu, J.; Corvis, Y.; Chanéac, C.; Viana, B.; Romdhane, F. B.; Scherman, D.; Mignet, N.; Richard, C. Highly Sensitive Detection of Glucose in the Presence of Serum Based on Signal Amplification of Persistent Luminescence Nanoparticles Functionalized by Glucose Oxidase. Advanced Optical Materials 2025, 13 (4), 2402373. 10.1002/adom.202402373

(26) Ferjaoui, Z.; Liu, J.; Scherman, D.; Mignet, N.; Richard, C. Improvement of Hydrogen Peroxide and Glucose Detection in Serum Using Persistent Luminescent Nanoparticles: Impact of Synthesis Parameters and Particle Size. ChemNanoMat 2024, 10 (7), e202400078. 10.1002/cnma.202400078

(27) Chen, Y.; Wu, J.; Banik, J.; Gurov, D.; Wang, Y.; Bao, R.; Wang, L.; Huang, K. Persistent Luminescence Nanoparticle-Based Biosensors. Bioconjugate Chem. 2026, 37 (4), 605–616. 10.1021/acs.bioconjchem.5c00624

(28) Zhou, J.; Leaño, J. L.; Liu, Z.; Jin, D.; Wong, K.; Liu, R.; Bünzli, J. G. Impact of Lanthanide Nanomaterials on Photonic Devices and Smart Applications. Small 2018, 14 (40), 1801882. 10.1002/smll.201801882

(29) Da Silva, M. N.; De Carvalho, J. M.; De Abreu Fantini, M. C.; Chiavacci, L. A.; Bourgaux, C. Nanosized ZnGa2 O4Q:Cr^3+^ Spinels as Highly Luminescent Materials for Bioimaging. ACS Appl. Nano Mater. 2019, 2 (11), 6918–6927. 10.1021/acsanm.9b01417

(30) Xiahou, J.; Zhu, Q.; Li, F.; Jin, M.; Zhu, L.; Huang, S.; Zhang, T.; Sun, X.; Li, J.-G. Regulating the Trap Distribution of ZnGa2 O_4_ □:Cr^3+^ by Li^+^/Ga^3+^ Doping for Upconversion-like Trap Energy Transfer NIR Persistent Luminescence. Inorg. Chem. Front. 2023, 10 (7), 2174–2188. 10.1039/D3QI00184A

(31) Jia, D.; Gao, W.; Xu, W.; Zhang, X.; Gao, D. Insights into the Microscopic Mechanism of Persistent Luminescence in Cr^3+^-Doped ZnGa O Phosphors. J. Mater. Chem. C 2026, 10.1039.D5TC04418A. 10.1039/D5TC04418A

(32) Calderón-Olvera, R. M.; Arroyo, E.; Jankelow, A. M.; Bashir, R.; Valera, E.; Ocaña, M.; Becerro, A. I. Persistent Luminescence Zn2 GeO^4^ □:Mn^2+^ Nanoparticles Functionalized with Polyacrylic Acid: One-Pot Synthesis and Biosensing Applications. ACS Appl. Mater. Interfaces 2023, 15 (17), 20613–20624. 10.1021/acsami.2c21735

(33) Ferjaoui, Z.; Liu, J.; Matuszewska, C.; Chanéac, C.; Viana, B.; Bouzigues, C.; Scherman, D.; Mignet, N.; Richard, C. Chromium-Doped Zinc Gallate Nanoparticles for Enhanced Enzyme-Linked Immunosorbent Assay Sensitivity: Optimization of Synthesis and Functionalization Strategies for Ultra-Low IgG Detection. Small Science 2025, 5 (10), 2500177. 10.1002/smsc.202500177

(34) Ferjaoui, Z.; Gaillard, E.; Scherman, D.; Mignet, N.; Richard, C. A Grinding-Free Synthesis Strategy of Persistent Luminescence Nanoprobes with Enhanced Optical Performance for PSA Detection. Chemical Engineering Journal 2026, 548, 181741. 10.1016/j.cej.2026.181741

(35) Ferjaoui, Z.; Vokaty, F.; Alem, H.; Scherman, D.; Mignet, N.; Richard, C. A Multiformat Alginate Hydrogel Platform for Persistent Luminescence-Based Biomolecule Detection in Human Serum. ACS Applied Bio Materials 2026, 9 (22), 10945–10959. 10.1021/acsabm.6c01722

(36) Parolo, C.; Sena-Torralba, A.; Bergua, J. F.; Calucho, E.; Fuentes-Chust, C.; Hu, L.; Rivas, L.; Álvarez-Diduk, R.; Nguyen, E. P.; Cinti, S.; Quesada-González, D.; Merkoçi, A. Tutorial: Design and Fabrication of Nanoparticle-Based Lateral-Flow Immunoassays. Nat Protoc 2020, 15 (12), 3788–3816. 10.1038/s41596-020-0357-x

(37) Hassibian, S.; Esmaelpourfarkhani, M.; Alibolandi, M.; Ramezani, M.; Taghdisi, S. M.; Dehnavi, S. M.; Abnous, K. From Indirect ELISA to Advanced Lateral Flow Assays: Advances and Applications in Food Quality and Safety Monitoring. BioNanoSci. 2026, 16 (8), 489. 10.1007/s12668-026-02732-0

(38) Hang, Y.; Wang, A.; Wu, N. Plasmonic Silver and Gold Nanoparticles: Shape- and Structure-Modulated Plasmonic Functionality for Point-of-Caring Sensing, Bio-Imaging and Medical Therapy. Chem. Soc. Rev. 2024, 53 (6), 2932–2971. 10.1039/D3CS00793F

(39) Hou, F.; Sun, S.; Abdullah, S. W.; Tang, Y.; Li, X.; Guo, H. The Application of Nanoparticles in Point-of-Care Testing (POCT) Immunoassays. Anal. Methods 2023, 15 (18), 2154–2180. 10.1039/D3AY00182B

(40) Sena-Torralba, A.; Álvarez-Diduk, R.; Parolo, C.; Piper, A.; Merkoçi, A. Toward Next Generation Lateral Flow Assays: Integration of Nanomaterials. Chem Rev 2022, 122 (18), 14881–14910. 10.1021/acs.chemrev.1c01012

(41) Wang, N.; Fuh, J. Y. H.; Dheen, S. T.; Senthil Kumar, A. Synthesis Methods of Functionalized Nanoparticles: A Review. Bio-des. Manuf. 2021, 4 (2), 379–404. 10.1007/s42242-020-00106-3

(42) Miller, J. B.; Harris, J. M.; Hobbie, E. K. Purifying Colloidal Nanoparticles through Ultracentrifugation with Implications for Interfaces and Materials. Langmuir 2014, 30 (27), 7936–7946. 10.1021/la404675v

(43) Krishna, R. H.; Nagabhushana, B. M.; Nagabhushana, H.; Murthy, N. S.; Sharma, S. C.; Shivakumara, C.; Chakradhar, R. P. S. Effect of Calcination Temperature on Structural, Photoluminescence, and Thermoluminescence Properties of Y2 O^3^ □:Eu3+ Nanophosphor. J. Phys. Chem. C 2013, 117 (4), 1915–1924. 10.1021/jp309684b

(44) Winkler, M.; Rhein, F.; Nirschl, H.; Gleiss, M. Real-Time Modeling of Volume and Form Dependent Nanoparticle Fractionation in Tubular Centrifuges. Nanomaterials 2022, 12 (18), 3161. 10.3390/nano12183161

(45) Zhan, L.; Guo, S.; Song, F.; Gong, Y.; Xu, F.; Boulware, D. R.; McAlpine, M. C.; Chan, W. C. W.; Bischof, J. C. The Role of Nanoparticle Design in Determining Analytical Performance of Lateral Flow Immunoassays. Nano Lett. 2017, 17 (12), 7207–7212. 10.1021/acs.nanolett.7b02302

(46) Li, Y.; Cui, Z.; Huang, L.; Zhang, D.; Shen, Y.; Cheng, J.; Wang, J. Aggregation-based Analytical Chemistry in Point-of-care Nanosensors. Aggregate 2024, 5 (5), e559. 10.1002/agt2.559

(47) Mousseau, F.; Féraudet Tarisse, C.; Simon, S.; Gacoin, T.; Alexandrou, A.; Bouzigues, C. I. Multititration: The New Method for Implementing Ultrasensitive and Quantitative Multiplexed In-Field Immunoassays Despite Cross-Reactivity? Anal. Chem. 2023, 95 (36), 13509–13518. 10.1021/acs.analchem.3c01846

(48) Mousseau, F.; Féraudet Tarisse, C.; Simon, S.; Gacoin, T.; Alexandrou, A.; Bouzigues, C. I. Luminescent Lanthanide Nanoparticle-Based Imaging Enables Ultra-Sensitive, Quantitative and Multiplexed in Vitro Lateral Flow Immunoassays. Nanoscale 2021, 13 (35), 14814–14824. 10.1039/D1NR03358A

(49) Rashed, N. S.; Zayed, S.; Abdelazeem, A.; Fouad, F. Development and Validation of a Green HPLC Method for the Analysis of Clorsulon, Albendazole, Triclabendazole and Ivermectin Using Monolithic Column: Assessment of the Greenness of the Proposed Method. Microchemical Journal 2020, 157, 105069. 10.1016/j.microc.2020.105069

(50) Jain, P. S.; Chaudhari, A. J.; Patel, S. A.; Patel, Z. N.; Patel, D. T. Development and Validation of the UV-Spectrophotometric Method for Determination of Terbinafine Hydrochloride in Bulk and in Formulation. Pharmaceutical Methods 2011, 2 (3), 198–202. 10.4103/2229-4708.90364

(51) Shao, P.; Chen, D.; Lun, Z.; Wu, Y.; Chen, Z.; Xiao, Y.; Xiong, P.; Wang, S.; Viana, B.; Im, W. B.; Yang, Z. Near-Infrared Mechanoluminescence from Cr^3+^-Doped Spinel Nanoparticles for Potential Oral Diseases Detection. Small 2024, 20 (45), 2402352. 10.1002/smll.202402352

(52) Matuszewska, C.; Mazon Anselmo, I.; Chaboud, M.; Mercier, D.; Ferjaoui, Z.; Richard, C.; Viana, B.; Chaneac, C. Elucidating the Mechanism behind the Enhancement of Persistent Luminescence in ZnGa^2^ O^4^ □: Cr^3+^ Nanoparticles upon H O Exposure. Advanced Optical Materials 2026, 14 (12), e02409. 10.1002/adom.202502409

(53) Glais, E.; Pellerin, M.; Castaing, V.; Alloyeau, D.; Touati, N.; Viana, B.; Chanéac, C. Luminescence Properties of ZnGa2 O_4_ □:Cr^3+^, Bi^3+^ Nanophosphors for Thermometry Applications. RSC Adv. 2018, 8 (73), 41767–41774. 10.1039/C8RA08182D

(54) Wang, Q.; Zhang, S.; Li, Z.; Zhu, Q. Near Infrared-Emitting Cr3+/Eu3+ Co-Doped Zinc Gallogermanate Persistence Luminescent Nanoparticles for Cell Imaging. Nanoscale Res Lett 2018, 13 (1), 64. 10.1186/s11671-018-2477-6

(55) Paterson, A. S.; Raja, B.; Garvey, G.; Kolhatkar, A.; Hagström, A. E. V.; Kourentzi, K.; Lee, T. R.; Willson, R. C. Persistent Luminescence Strontium Aluminate Nanoparticles as Reporters in Lateral Flow Assays. Anal. Chem. 2014, 86 (19), 9481–9488. 10.1021/ac5012624

(56) Duan, X.; Yi, L.; Zhang, X.; Huang, S. Size-Dependent Optical Properties of Nanoscale and Bulk Long Persistent Phosphor SrAl2 O_4_ □:Eu^2+^, Dy^3+^. Journal of Nanomaterials 2015, 2015 (1), 298692. 10.1155/2015/298692

(57) Huang, C.; Jia, B.; Jiang, R.; Li, Q.; Liu, X.; Long, C.; Zhang, P.; Feng, B.; Qing, T. A Persistent Luminescent Lateral Flow Immunoassay for Rapid and Accurate Detection of Estradiol in Real Samples. Analytica Chimica Acta 2026, 1381, 344813. 10.1016/j.aca.2025.344813

(58) Bian, L.; Li, Z.; He, A.; Wu, B.; Yang, H.; Wu, Y.; Hu, F.; Lin, G.; Zhang, D. Ultrabright Nanoparticle-Labeled Lateral Flow Immunoassay for Detection of Anti-SARS-CoV-2 Neutralizing Antibodies in Human Serum. Biomaterials 2022, 288, 121694. 10.1016/j.biomaterials.2022.121694

(59) Danthanarayana, A. N.; Brgoch, J.; Willson, R. C. Photoluminescent Molecules and Materials as Diagnostic Reporters in Lateral Flow Assays. ACS Appl. Bio Mater. 2022, 5 (1), 82–96. 10.1021/acsabm.1c01051

(60) Kumar, D.; Jain, A.; Oberoi, H. S.; Chauhan, K. Nano-Biosensing Meets Point-of-Care: Critical Review of Nanoparticle-Based Signal Amplification in Lateral Flow Assays. Nano Trends 2026, 13, 100194. 10.1016/j.nwnano.2026.100194

(61) Huang, C.; Zheng, B.-Y.; Li, Z.-F.; Qin, Y.-F.; Jiao, Y.-J.; Zhang, L.; Cui, L.-B.; Wen, T. Development of a Lateral Flow Immunoassay Strips for Rapid Antigen Detection of Dabie Bandavirus. ACS Omega 2025, acsomega.5c08185. 10.1021/acsomega.5c08185

(62) Zhan, L.; Granade, T.; Liu, Y.; Wei, X.; Youngpairoj, A.; Sullivan, V.; Johnson, J.; Bischof, J. Development and Optimization of Thermal Contrast Amplification Lateral Flow Immunoassays for Ultrasensitive HIV P24 Protein Detection. Microsyst Nanoeng 2020, 6 (1), 54. 10.1038/s41378-020-0168-9

(63) Song, Q.; Lu, Y.; Liu, Y.; Qian, S.; Liao, Y.; Han, A.-X.; Wei, Y.; Wang, K.; Zheng, J.; Wang, Y. An Ultrabright Lanthanide-Doped Luminescent Nanotag for a Smartphone-Based Visual and Portable Lateral Flow Immunoassay of Procalcitonin and Rapid Diagnosis of Bacterial Infection. ACS Appl. Nano Mater. 2025, 8 (23), 12011–12020. 10.1021/acsanm.5c01565

(64) Abdelwahed, A.; Eskildsen, C. E.; Panariello, L.; Shamsabadi, A.; Sadler, C. J.; Wilkes, E. H.; Galvanin, F.; Cheng, Y.; Carvalho, S.; Saso, S.; Stevens, M. M. A Rational Optimization Approach for the Development of a Multiplexed Lateral Flow Immunoassay: Detection of Nonepithelial Ovarian Cancer Markers in Human Serum. Advanced Science 2026, 13 (31), e23192. 10.1002/advs.202523192

(65) Cao, L.; Fang, C.; Liang, Y.; Zhao, X.; Jiang, Y.; Chen, Z. An Integrated Electrochemical Immunochromatographic Test Strip Based on the Amplification of Gold Nanoparticles for Quantitative Detection of Alpha-Fetoprotein. j nanosci nanotechnol 2016, 16 (12), 12187–12193. 10.1166/jnn.2016.12983

(66) Kim, S. K.; Lee, J. U.; Jeon, M. J.; Kim, S.-K.; Hwang, S.-H.; Hong, M. E.; Sim, S. J. Bio-Conjugated Nanoarchitectonics with Dual-Labeled Nanoparticles for a Colorimetric and Fluorescent Dual-Mode Serological Lateral Flow Immunoassay Sensor in Detection of SARS-CoV-2 in Clinical Samples. RSC Adv. 2023, 13 (39), 27225–27232. 10.1039/D3RA04373H

(67) Gao, Y.; Shi, J.; Wu, C.; Cao, L.; Liu, L.; Wang, J.; Luo, X.; Zhang, X.; Zhang, Y. Functional Green-Emitting Mn^2+^-Doped Zinc Germanate Persistent Luminescent Nanoparticles for Dual-Mode Immunochromatographic Detection. Anal. Chem. 2024, 96 (14), 5694–5701. 10.1021/acs.analchem.4c00716

(68) Danthanarayana, A. N.; Finley, E.; Vu, B.; Kourentzi, K.; Willson, R. C.; Brgoch, J. A Multicolor Multiplex Lateral Flow Assay for High-Sensitivity Analyte Detection Using Persistent Luminescent Nanophosphors. Anal. Methods 2020, 12 (3), 272–280. 10.1039/C9AY02247C

