## Supplementary Information for "Tuning Lateral Flow Immunoassay Sensitivity through Post-Synthesis Processing of Persistent Luminescent Nanoprobes"

| 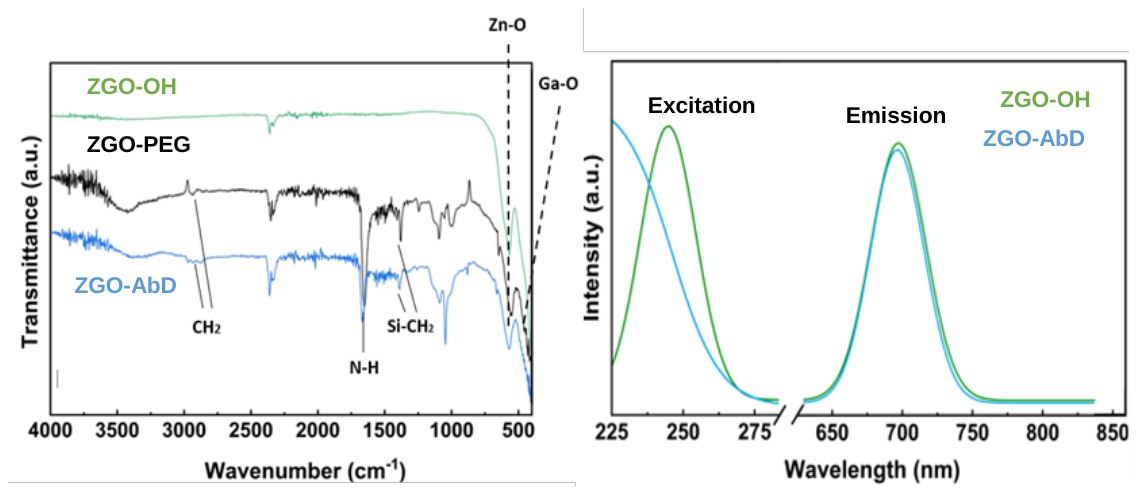  **(A)** | 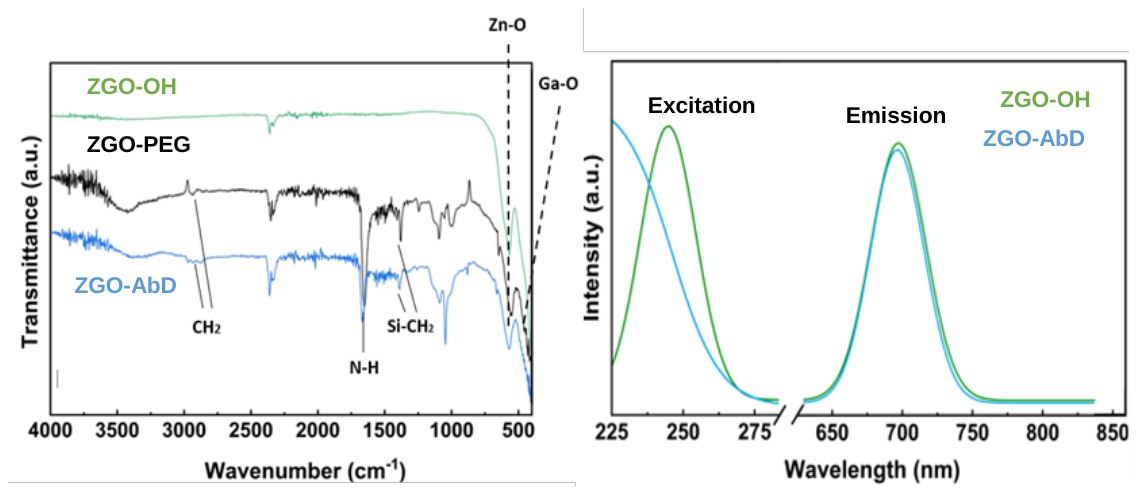  **(B)** |
| --- | --- |
| 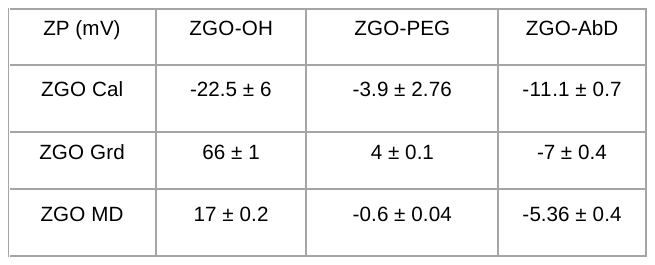  **(C)** | |

**Figure S1**. (A) FTIR spectra of ZGO-OH, ZGO-PEG NPs and ZGO-AbD; (B) Excitation and emission spectra of ZGO-OH and ZGO-AbD; and (C) Zeta potential table for each ZGO type depending on functionalization step.

**Table S1**. Migration buffer formulations evaluated during LFIA optimization

| **Buffer** | **PBS** | **Tween 20 (%)** | **BSA (%)** | **NaCl (%)** | **Sucrose (%)** |
| --- | --- | --- | --- | --- | --- |
| 1 | + | 2 | 4 | – | – |
| 2 | + | 1 | 4 | – | – |
| 3 | + | 2 | 2 | – | – |
| 4 | + | 0.5 | 2 | – | – |
| 5 | + | 0.5 | 4 | – | – |
| 6 | + | 0.5 | 2 | 0.5 | 3 |
| 7 | + | 0.5 | 2 | 2 | 3 |
| 8 | + | 0.5 | 2 | 1 | 3 |
| 9 | + | 0.5 | 2 | 1 | 2 |
| 10 | + | 0.5 | 2 | 1 | 4 |

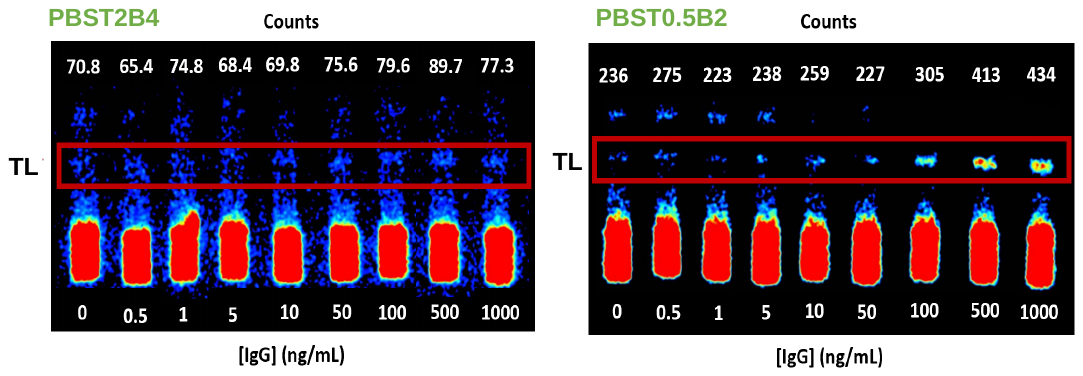

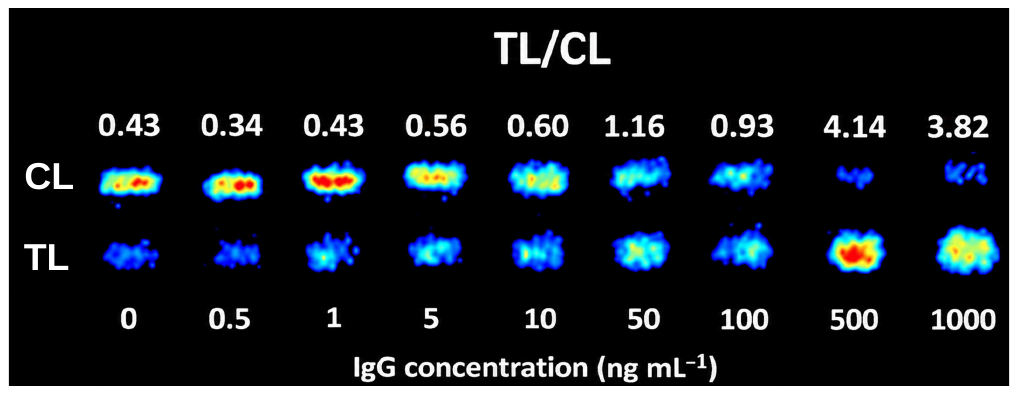

**Figure S2.** Comparison of ZGO-AbD LFIA responses obtained with PBST2B4, PBST0.5B2 and PBST0.5B2NaCl1Sucrose3 migration buffers for rabbit IgG detection

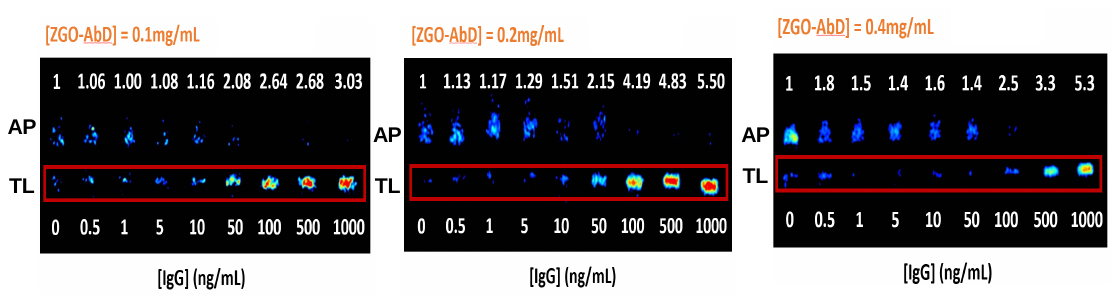

Figure S3. Comparison of LFIA responses obtained with different ZGO-AbD concentrations for rabbit IgG detection. AP indicates the absorbent pad, while TL indicates the test line used for signal quantification.

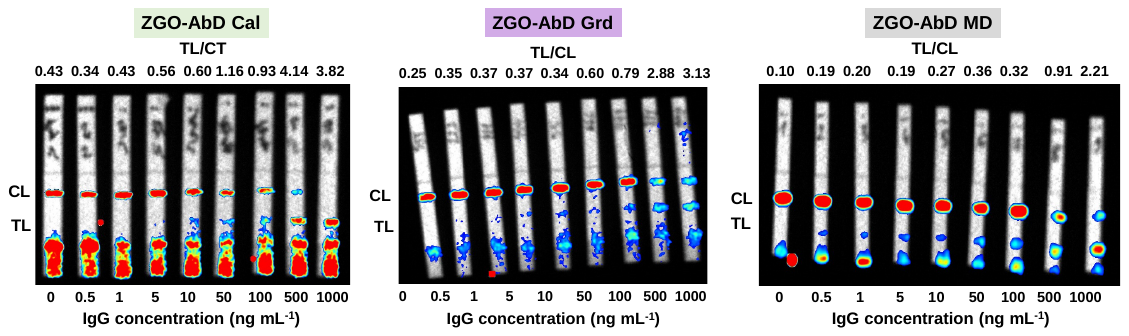

**(a)**

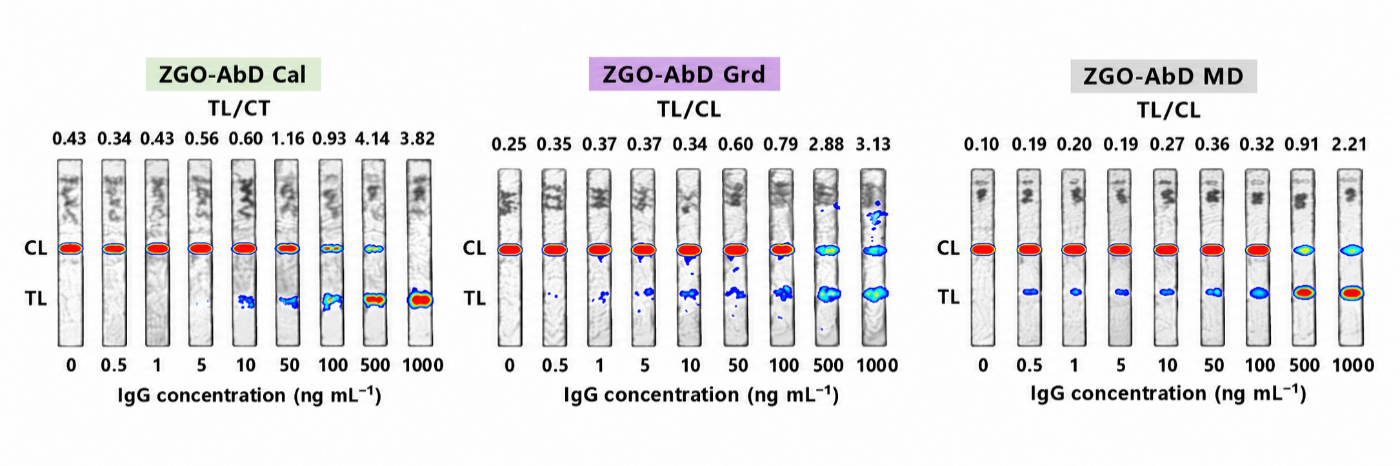

**(b)**

**Figure S4:** (a) Raw images acquired using the optimized CCD camera settings. (b) Corresponding images obtained after image processing. All calibration curves presented in this manuscript were generated using the raw, unprocessed images.

| 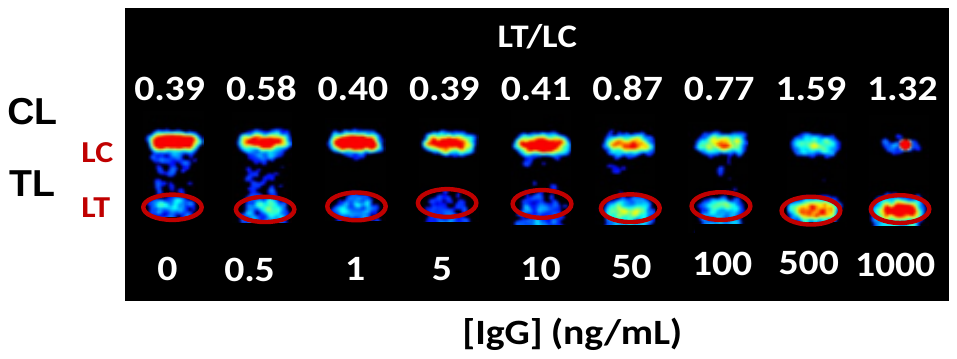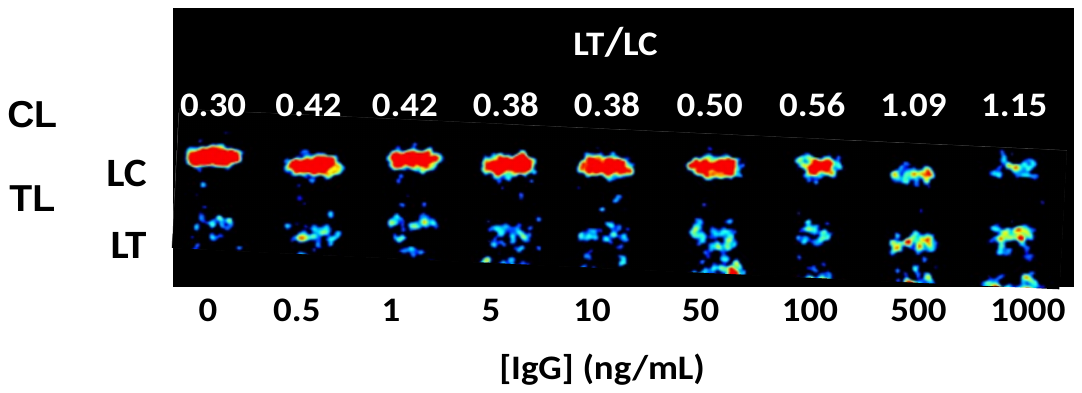  **(B)**  **(A)** | 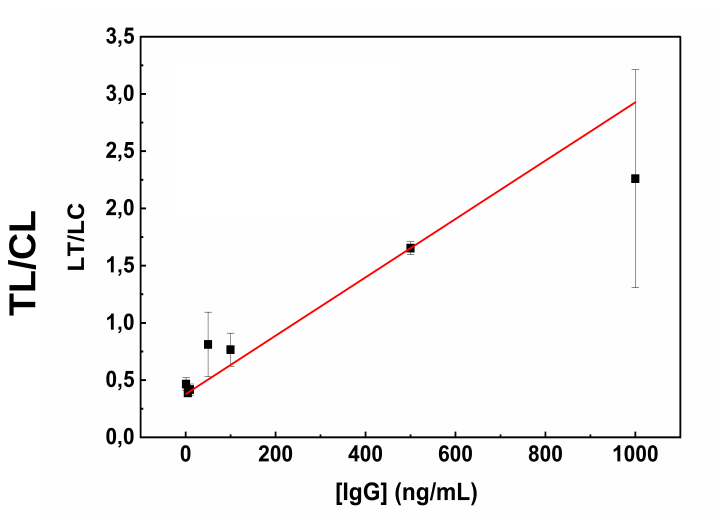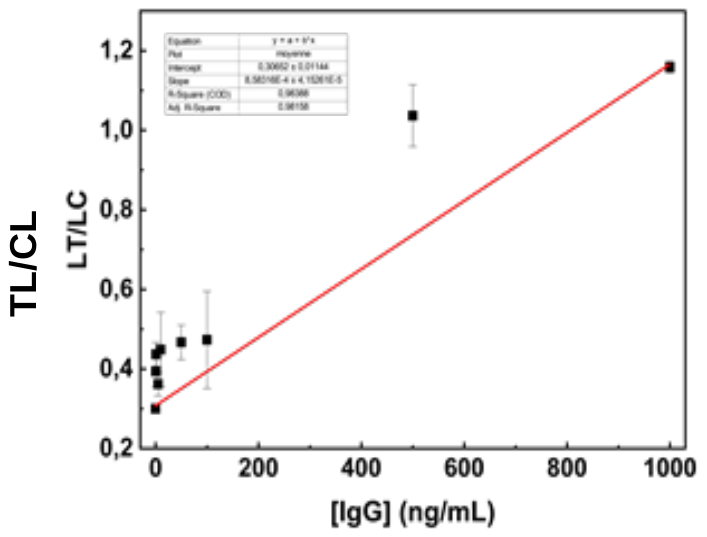 |
| --- | --- |

**Figure S5.** Comparison of LFIA responses obtained with different migration time: (A) at 5 min and (B) at 15 min.

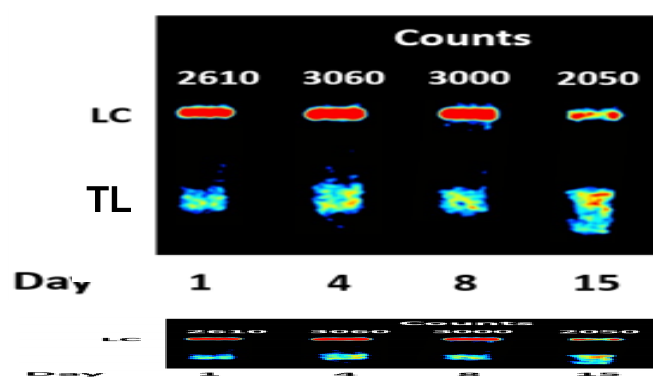

**Figure S6**. Stability evaluation of functionalized ZGO-AbD MD nanoparticles over time 15 days
