## Supplementary material for "Tuning Lateral Flow Immunoassay Sensitivity through Post-Synthesis Processing of Persistent Luminescent Nanoprobes": Figures and Figure Legends

**Graphical Abstract:** In this study, the sensitivity of a persistent-luminescence lateral flow immunoassay (LFIA) was tuned by controlling the post-synthesis processing of ZnGa_2_O_4_ nanoparticles. Sequential grinding and centrifugal size selection reduced nanoparticle aggregation and improved their membrane transport, leading to a progressive improvement of the rabbit IgG LOD from 1 to 0.2 ng mL^-1^. Optimization of the migration time further demonstrated the importance of assay kinetics, while the optimized antibody-functionalized ZGO-AbD MD system enabled rabbit IgG detection in human serum.

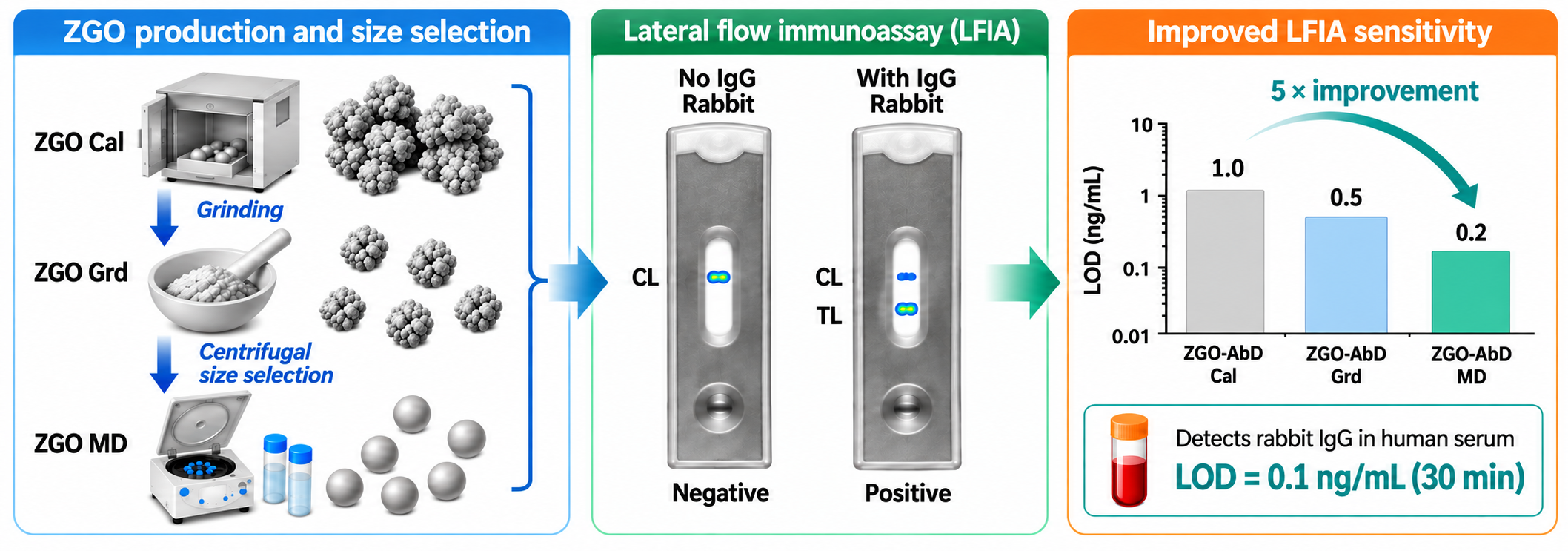

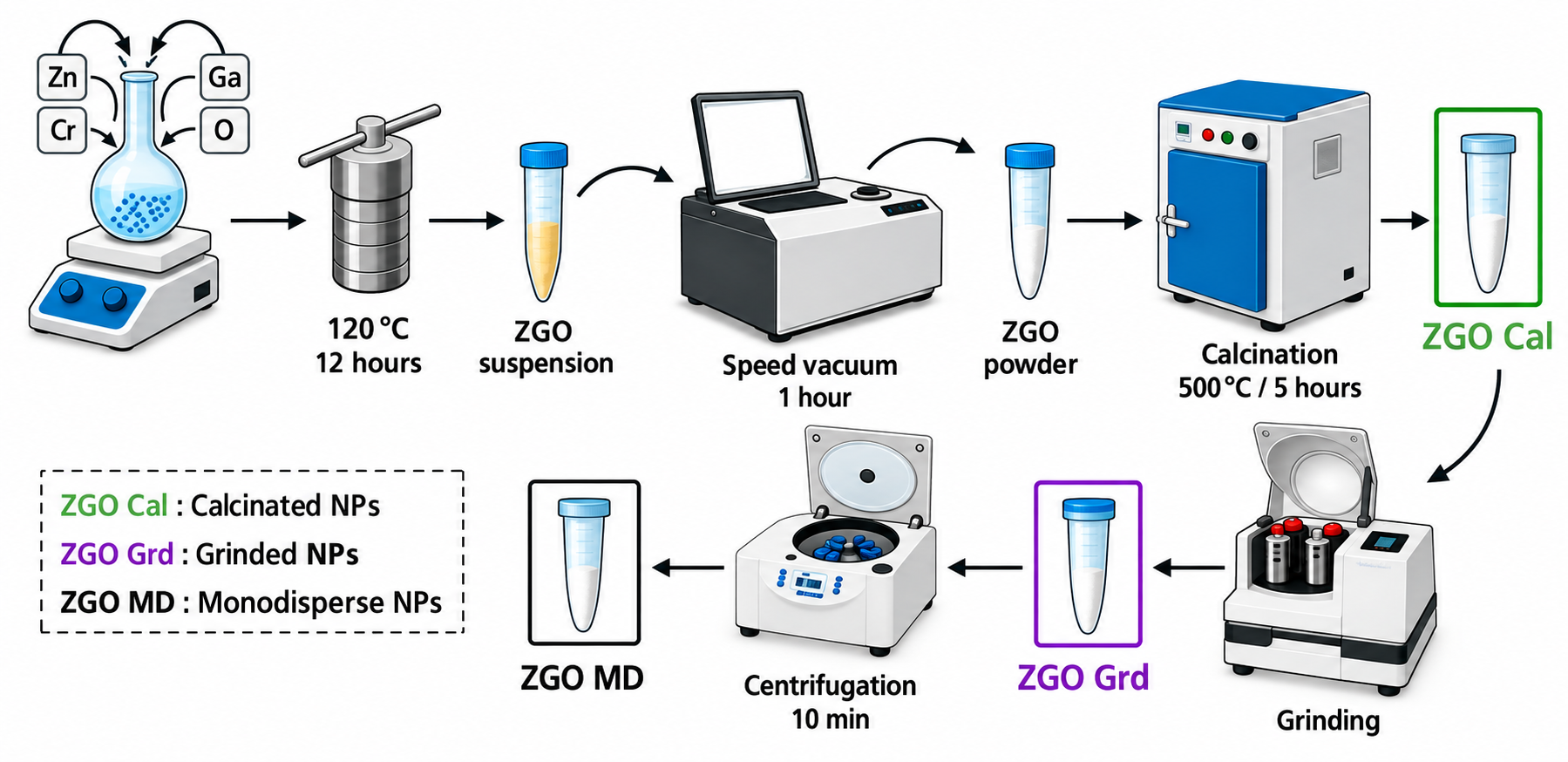

**Figure 1**. Representation of the complete synthesis of ZGO nanoparticles.

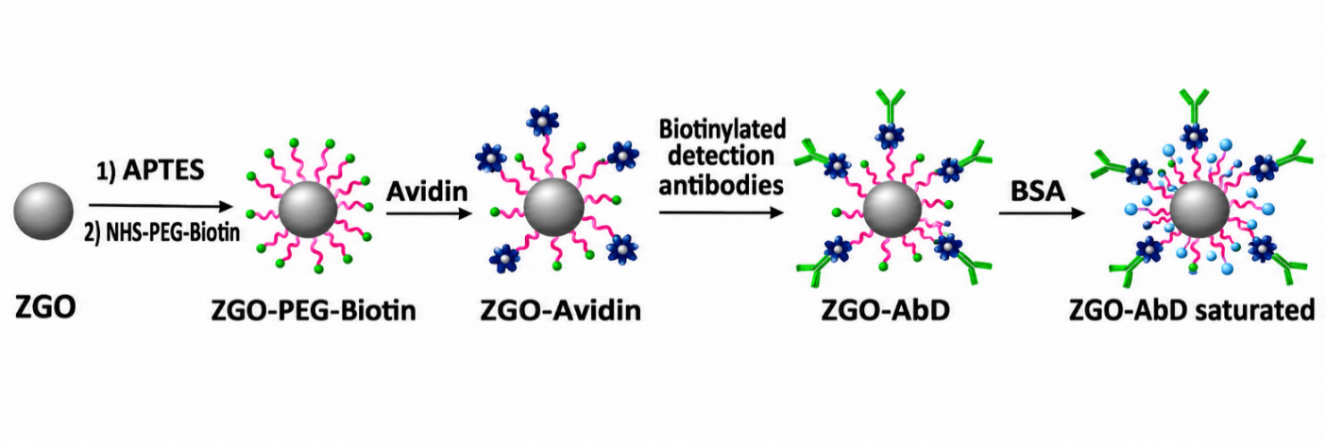

**Figure 2**. Representation of the multi-step functionalization of ZGO

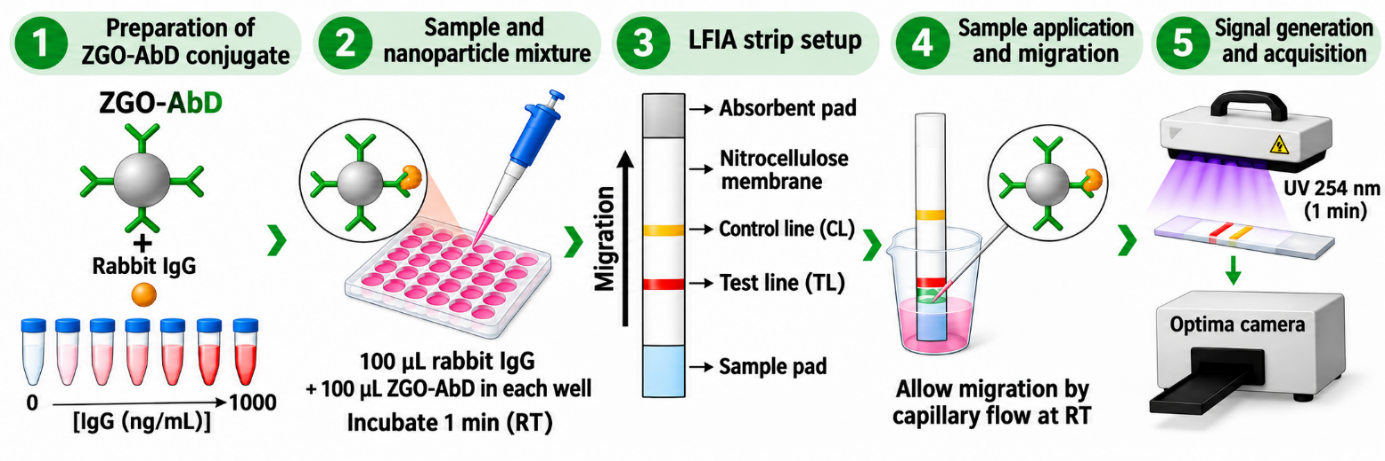

**Figure 3:** Protocol used for the LFIA assay (RT: room temperature).

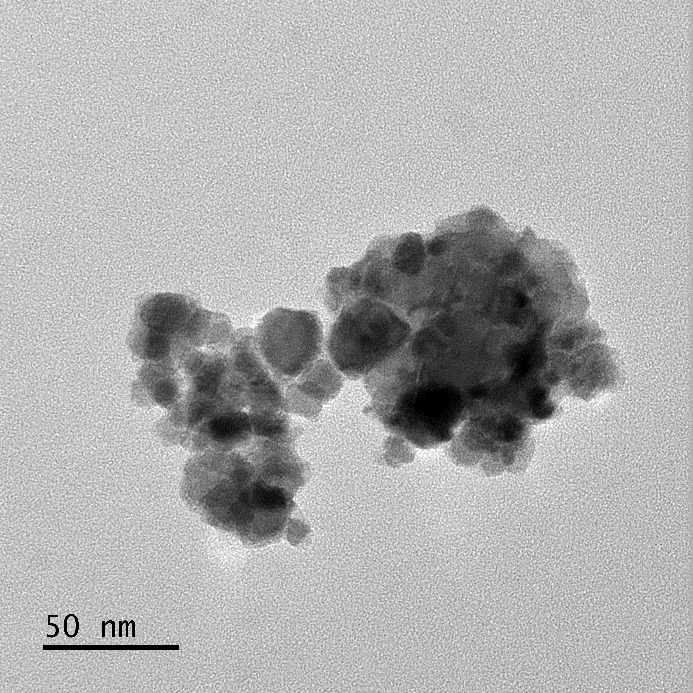

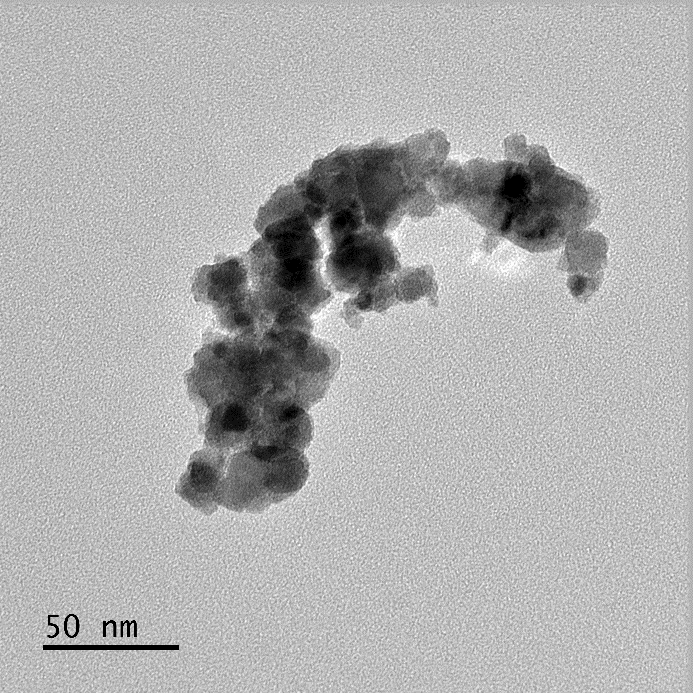

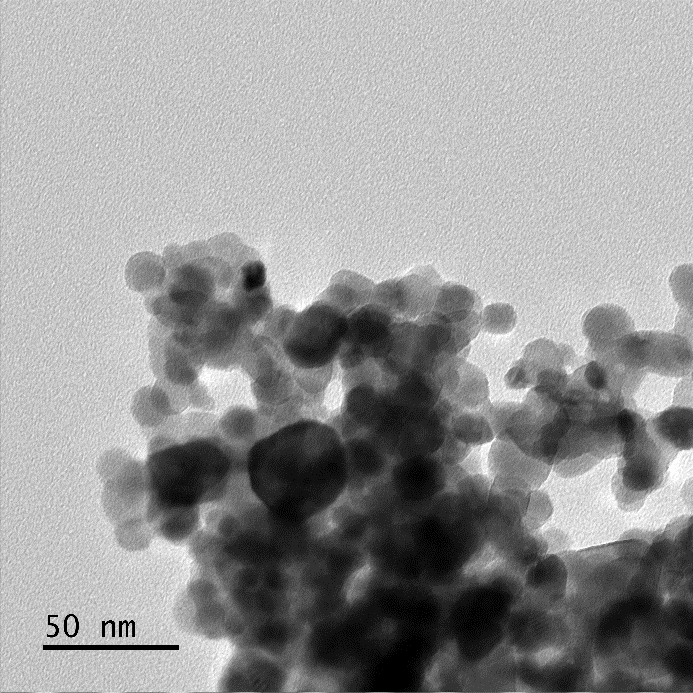

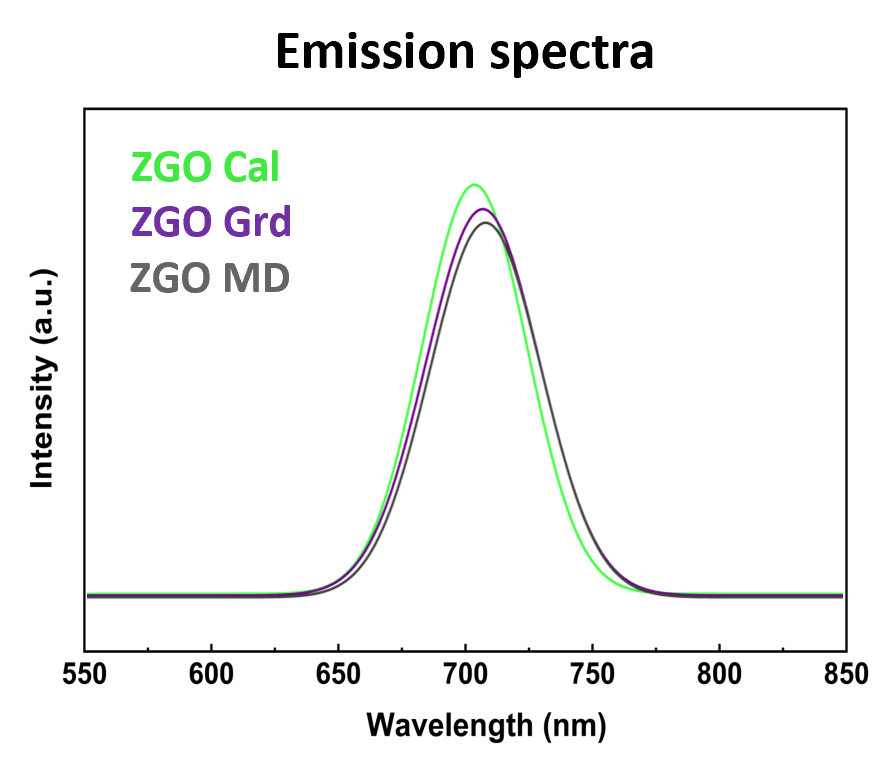

**ZGO Cal**

**ZGO Grd**

**ZGO MD**

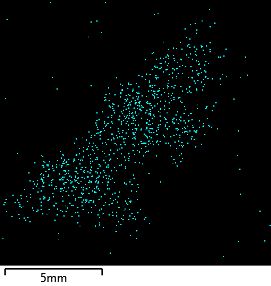

O

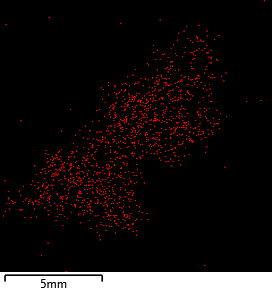

Zn

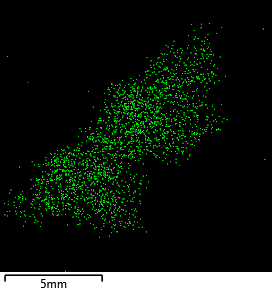

Ga

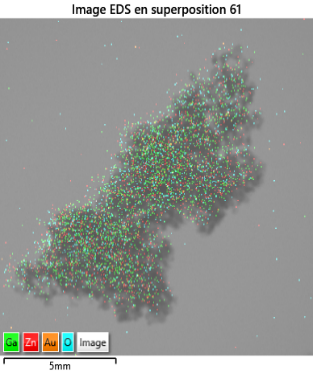

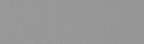

**(A)**

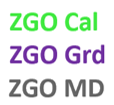

**(B)**

**(C)**

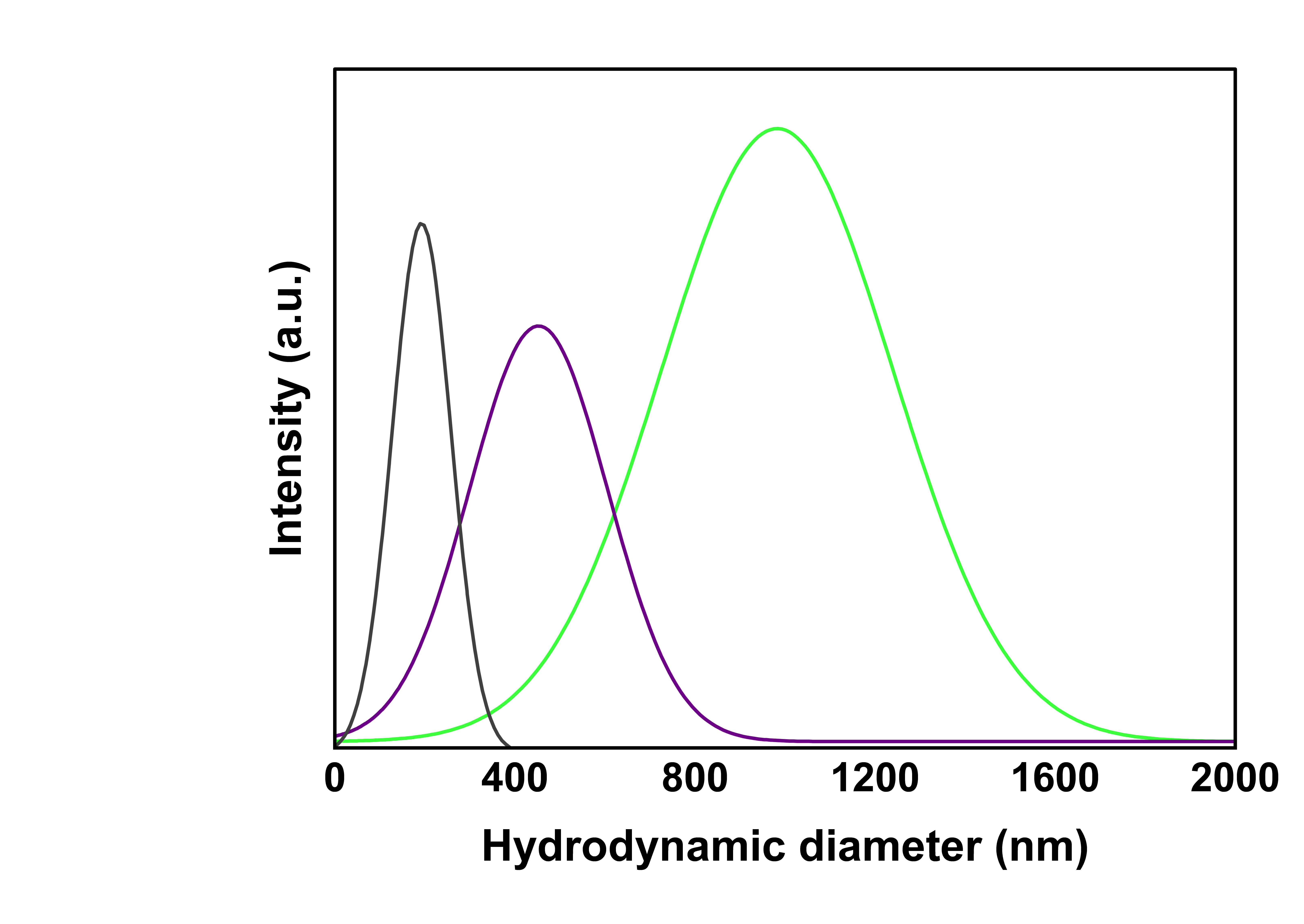

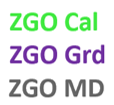

**(D)**

Figure 4. (A) TEM images of ZGO particles (B) Emission spectrum of ZGO particles (C) STEM-EDX ZGO component mapping and (D) Hydrodynamic diameter of ZGO particles measured by DLS.

| 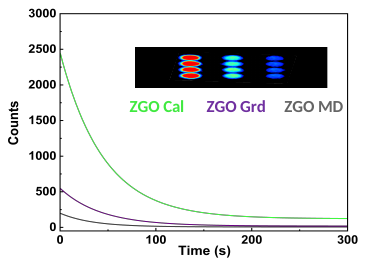  **(A)** | 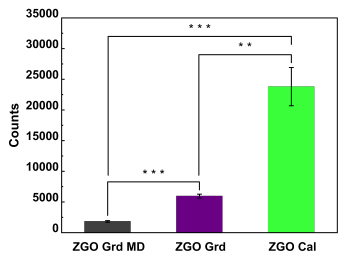  **(B)** |
| --- | --- |

**Figure 5.** (A) Persistent Luminescence decay over 5 minutes and (B) the total integrated signal of ZGOs (bar diagram). Results represent the mean ± standard deviation (n = 3, experiments performed in triplicate). **p < 0.01; ***p < 0.001.

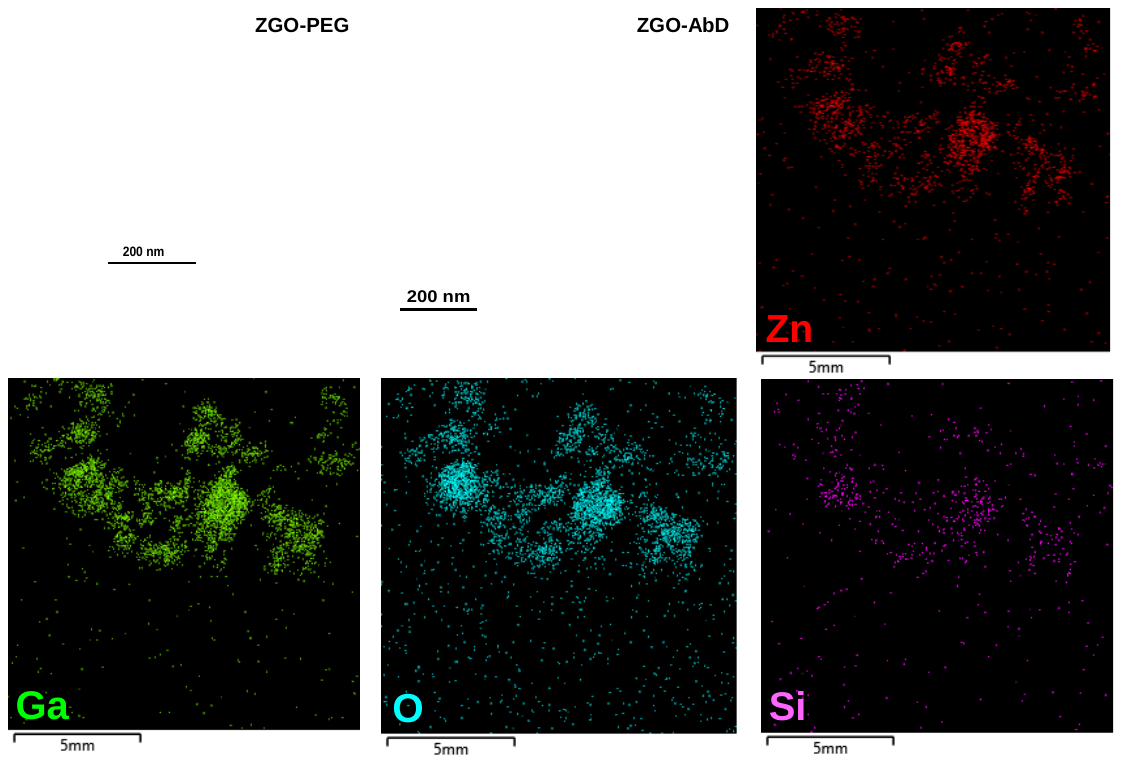

**Figure 6**. TEM images showing the morphology of functionalized ZGO-PEG Grd and ZGO-AbD Grd nanoparticles, and STEM-EDX elemental mapping of ZGO-AbD Grd nanoparticles.

| 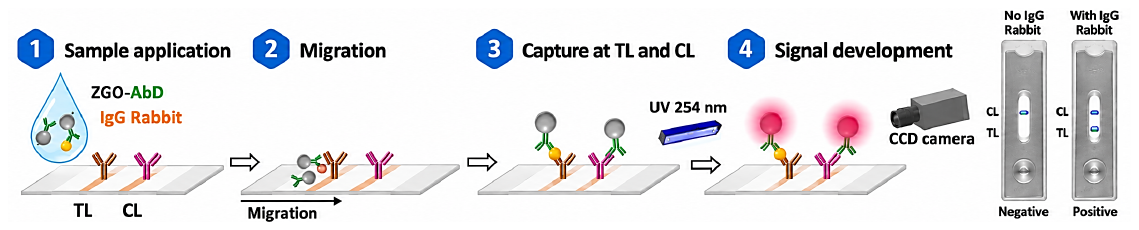 | | |
| --- | --- | --- |
| 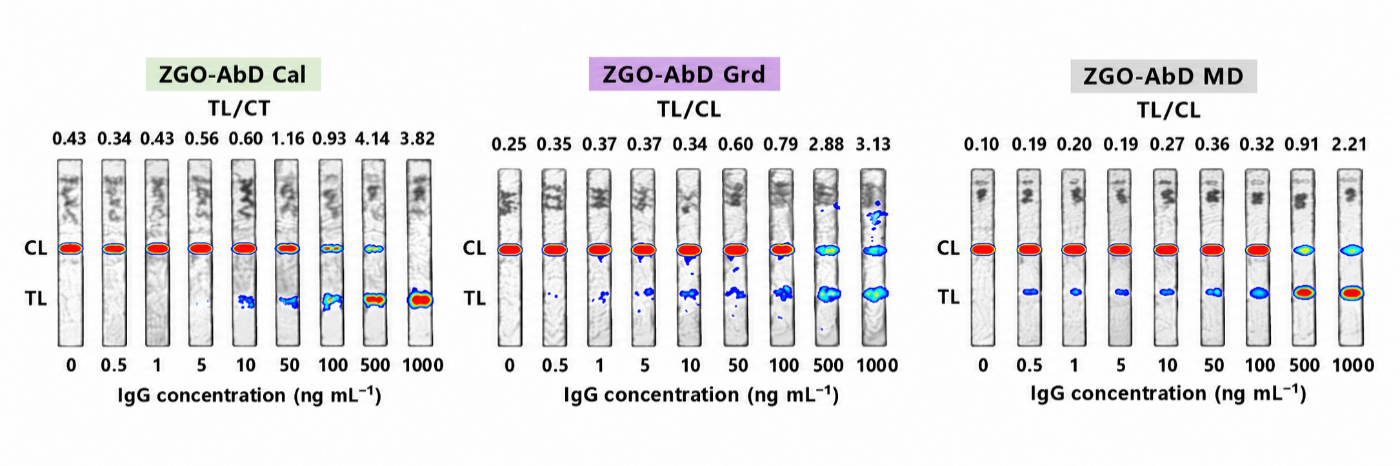 | | |
| 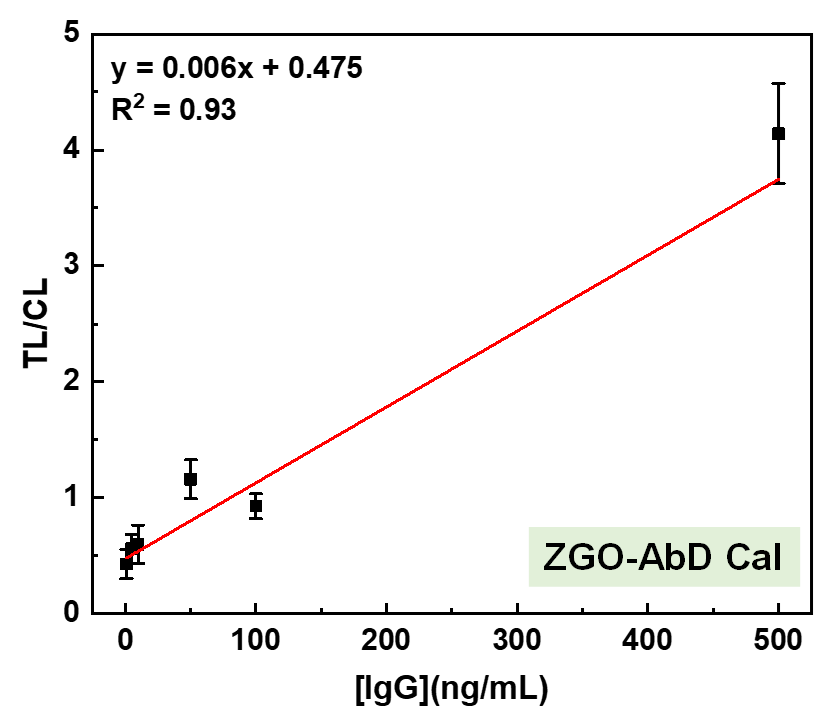 | 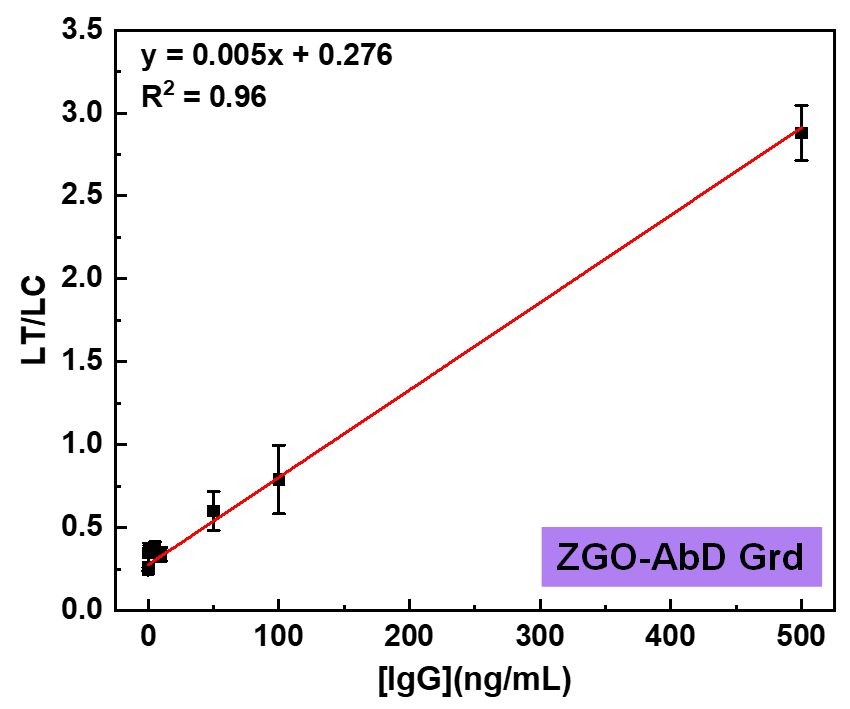 | 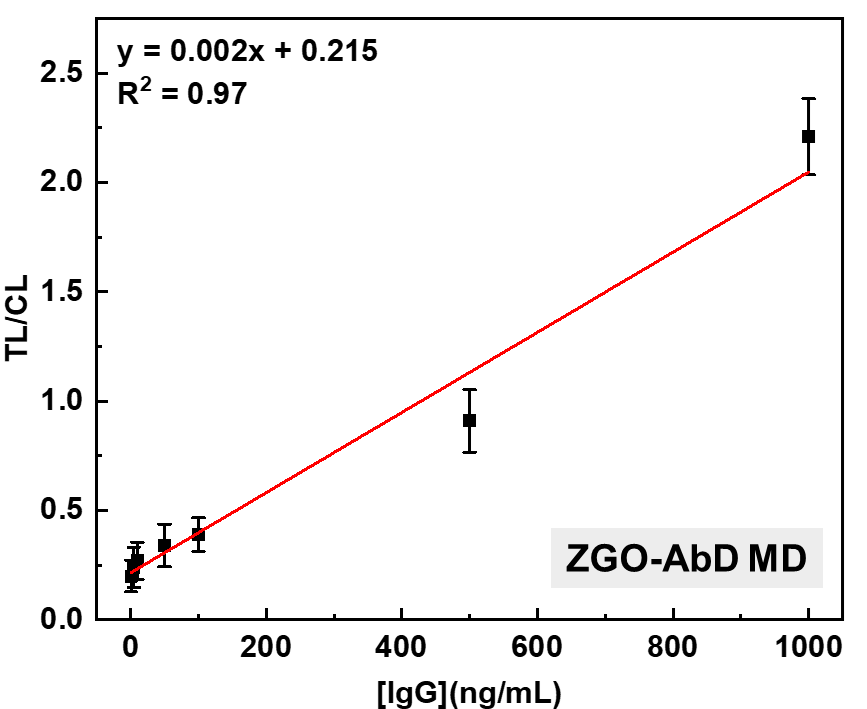 |

**Figure 8**. Effect of ZGO-AbD particle type on LFIA signal and LOD determination in the IgG assay using optimized conditions: PBST0.5B2NaCl 1Sucrose3, 30 min migration and [ZGO-AbD] = 0.2 mg. mL^-1^. (The images of the test strips shown in the first part of this figure were obtained by processing the raw images presented in Figure S4)

| 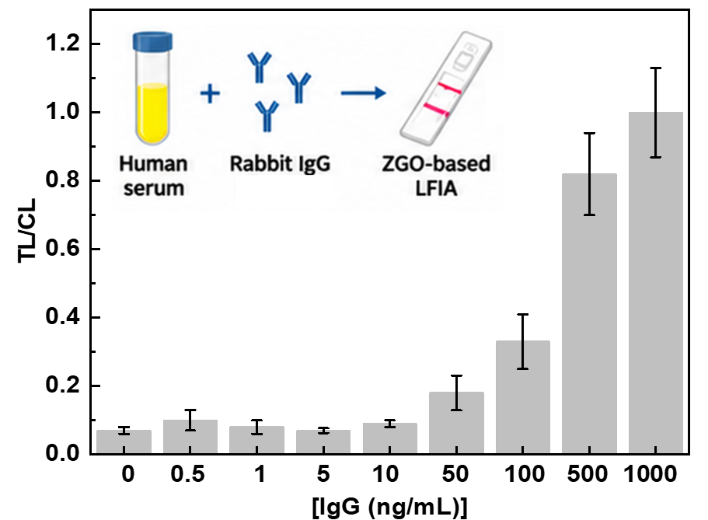 | 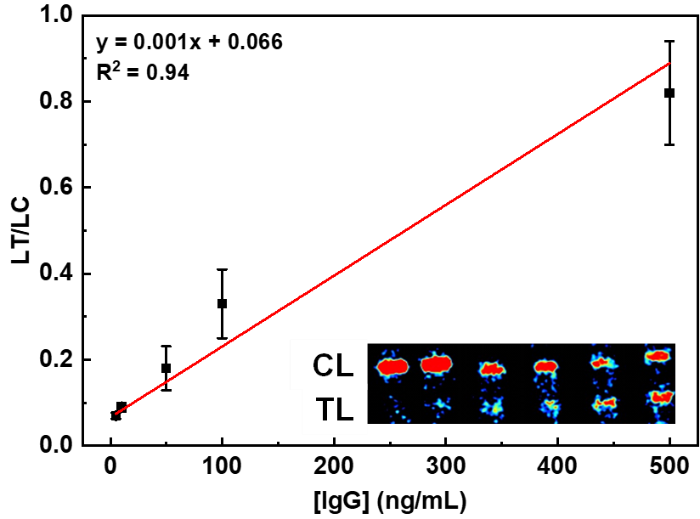 |
| --- | --- |

**Figure 9:** Quantification of rabbit IgG in human serum using ZGO-AbD MD after 30 min of migration.
